# Synthesis of ecological, phenotypic, chemical, and genetic data supports the stepwise evolution of pathogenicity in a fungal lineage containing multiple clinically relevant species

**DOI:** 10.64898/2026.12.12.773560

**Authors:** Thomas J. C. Sauters, Adiyantara Gumilang, David C. Rinker, Olivia L. Riedling, Peter Rocha, Manuel Rangel-Grimaldo, Alexander L. Cope, Thaila F. dos Reis, Huzefa A. Raja, Zijian Rong, Tyler N. Graf, Thodoris Danis, Camila Figueiredo Pinzan, Jos Houbraken, Nicholas H. Oberlies, Gustavo H. Goldman, Antonis Rokas

**Affiliations:** Department of Biological Sciences and Evolutionary Studies Initiative, Vanderbilt University, Nashville, TN, USA; Faculdade de Ciências Farmacêuticas de Ribeirão Preto, Universidade de São Paulo, São Paulo, Brazil; National Institute of Science and Technology in Human Pathogenic Fungi, São Paulo, Brazil; Departamento de Bioquímica e Química Orgânica, Instituto de Química, Universidade Estadual Paulista (UNESP), Araraquara, Brazil; Department of Chemistry and Biochemistry, University of North Carolina at Greensboro, Greensboro, NC, USA; Food and Indoor Mycology, Westerdijk Fungal Biodiversity Institute, Utrecht, The Netherlands

**Keywords:** medical mycology, convergent evolution, cryptic species, accidental pathogenicity, ecological filtering, clinical relevance

## Abstract

To understand the mechanisms underlying the evolution of opportunistic fungal pathogenicity, we generated and integrated extensive chemical, ecological, genetic, and phenotypic data from 35 *Aspergillus* species of a lineage containing multiple clinically relevant (CR) species, section *Fumigati*. We find that CR evolved multiple times independently, that it is not explained by ecological parameters such as species range or overlap with humans, and that CR species are more common in one of two major *Fumigati* clades. Thermotolerance and increased metabolite biosynthetic capacity evolved early during the *Fumigati* diversification and further increased in the CR species-dense clade. Genomically, CR is associated with regulatory differences in chemical response to heat stress, gene family size variation in secondary metabolism, and selection in cellular homeostasis genes. Our study suggests that the repeated CR emergence in this biomedically important lineage occurred stepwise and provides a rich resource of integrative data for studying its evolution.

## Introduction

Over the last billion years, fungi have repeatedly and independently evolved the ability to opportunistically colonize the human respiratory system^1^ and now cause over two million severe respiratory infections per year^2^. The genus *Aspergillus* is a major contributor to these respiratory infections and harbors many species that cause opportunistic respiratory disease^3^, most notably *Aspergillus fumigatus*, one of the most prevalent and notorious fungal pathogens^4^. *Aspergillus fumigatus* belongs to *Fumigati*, one of the 28 sections of the genus *Aspergillus*^5^ (a section is a taxonomic rank in between the species and genus ranks). Notably, several other disease-causing *Aspergillus* species are nested within section *Fumigati*^3^. Often labeled “cryptic”, these pathogens cause fewer infections and are often misidentified due to their high similarity to *A. fumigatus*^6,7^. For example, the cryptic pathogen *Aspergillus lentulus* can display virulence and antifungal drug resistance levels that exceed those of *A. fumigatus*^8^, raising concerns about emerging disease risk^8,9^.

Opportunistic fungal pathogens, including *Aspergillus* pathogens, primarily infect hosts with compromised immune systems; since these pathogens are typically environmentally acquired and not transmitted between hosts (with notable exceptions)^10,11^, infection is considered accidental. Thus, an important contributor to fungal disease is infection opportunity^12–14^. Unfortunately, our knowledge about the distribution and abundance of fungi in the natural environment is limited and largely stems from metagenomic studies^15,16^, hampering efforts to understand differences in infection opportunity between species. Within *Aspergillus*, the challenge is further exacerbated because ecological metagenomic studies often lack the specificity to identify individual species due to the high DNA sequence conservation of common fungal molecular markers^17^. For the same reason, few large cohort studies have identified the causative agents of severe aspergillosis at the species level^18,19^. However, studies like the Global Spore Sampling Project^20^ and the Global Standardized Soil Eukaryome Dataset^21^ have aggregated environmental distribution data for diverse fungal species, including clinically relevant species. Recent studies have coupled these data with machine learning approaches to infer the ranges of *Aspergillus* species and show that *Aspergillus* species ranges are influenced by both natural (e.g., seasonal variation) and anthropogenic (e.g., human impact) factors^22^. These advances provide a basis for testing whether ecological presence underlies fundamental differences between clinically and non-clinically relevant species, offering a path toward understanding the broader role of ecology in fungal disease incidence.

Since human fungal pathogens are typically opportunistic, the traits that contribute to the clinical presentation of their infections likely reflect key functional traits that enable them to compete in their natural ecological niches. For example, many opportunistic fungal pathogens live as saprobes, encountering biotic competition in soils. A common strategy to reduce biotic competition and capture nutrients is the production of secondary metabolites (SMs), such as gliotoxin. In nature, gliotoxin aids its fungal producers when competing for resources with bacteria via its antibiotic properties; in clinical contexts, gliotoxin has been shown to reduce the host immune response during *A. fumigatus* infection^23,24^. Notably, gliotoxin production in tandem with the metal-sequestering SM hexadehydroastechrome was associated with increased pathogenicity in the cryptic pathogen *Aspergillus fischeri*, a close relative of *A. fumigatus*^25^. SMs associated with metal homeostasis are also essential for pathogenicity in *A. fumigatus*^26^, but the relationship between pathogenicity, BGC diversity, and chemical profile remains unexplored across a broader range of species.

More broadly, traits that enable survival and/or reproduction within the host are expected to act as ecological filters and be commonly found in fungal pathogens^27^. Thermotolerance, hypoxia tolerance, immune evasion and/or resistance, and the ability to scavenge macro- and micro-nutrients are key functional traits of many opportunistic fungal pathogens^28^. For example, immune masking is present in several independently evolved *Saccharomycotina* yeast pathogens, including *Candida albicans*, *Nakaseomyces glabratus*, and *Candidozyma auris*^28^; thermotolerance and increased capacity for protein metabolism have repeatedly evolved across pathogenic genera of *Onygenales*^29^; mechanisms for maintaining iron homeostasis in recalcitrant environments have evolved in every major fungal pathogen; and within section *Fumigati*, several species can grow at temperatures far exceeding human body temperature^30^ and in low oxygen environments^31–34^. While our knowledge of fungal pathogen ecology is woefully incomplete, conditions that favor these infection-relevant traits seem to be common in the natural environments where fungal pathogens are found. Furthermore, fungal pathogens tend to originate within ecologically extremotolerant lineages, suggesting that natural stressors may be accidentally selecting traits that facilitate survival within mammalian hosts^35^. For example, saprophytic fungi routinely encounter low-oxygen, high-temperature conditions in compost-like environments, which are conditions also encountered within mammalian hosts^36,37^.

Prior work utilizing members of section *Fumigati* opened the door for deeper exploration into the genetic variation underlying the repeated evolution of pathogenicity. A study of 13 *Aspergillus* species, including 8 from section *Fumigati*, identified more than a thousand gene families with pathogen-specific evolutionary rates or whose size varied between pathogens and non-pathogens^38^. Individual deletion of 17 transcription factors with either varying evolutionary rates or gene family size variation in *A. fumigatus* showed that five reduced virulence in an invertebrate model of fungal disease^39^. Additionally, comparisons of the less pathogenic *A. fischeri* and the major pathogen *A. fumigatus* have revealed substantial variation in both the number of BGCs and their transcriptional expression profiles^13,40,41,42^.

If infection-relevant phenotypic, chemical, and genetic traits are present, how did they originate, and how are they distributed across clades that contain both pathogenic and non-pathogenic species, such as section *Fumigati*? To address these questions, we first established a clinical relevance (CR) metric for 35 species in section *Fumigati*. We generated, assembled, and annotated high-quality genomes and used them to infer a robust species phylogeny. By reconstructing CR ancestry across the section, we find that most CR species likely evolved the ability to cause infections independently, and that most CR species are found in one of two major clades. To understand the evolution of pathogenicity in the lineage, we tested the associations between diverse chemical, ecological, genetic, and phenotypic traits with species’ CR. We find that the last common ancestor of section *Fumigati* likely exhibited multiple infection-relevant traits, such as the ability to grow at human body temperature and increased metabolite biosynthetic capacity, that served as ecological filters for pathogenicity. In addition to thermotolerance and BGC richness, variation in CR across extant species also involved intensified selection in key genetic pathways, such as those involved in siderophore biosynthesis and cell wall composition. These results raise the hypothesis that the evolutionary path toward CR proceeded in a stepwise manner: first, the presence of certain traits, such as thermotolerance, in the section’s last common ancestor made growth inside immunocompromised hosts possible; subsequently, the repeated gain and/or loss of additional genetic, chemical, and phenotypic traits facilitated the evolution of CR in multiple species in the lineage. More broadly, our study provides a large integrative resource of ecological, phenotypic, chemical, and genomic data for a biomedically important fungal lineage.

## Results

### Clinical relevance repeatedly evolved in section *Fumigati*

#### *High-quality genomes, gene annotations, and a genome-scale phylogeny of section* Fumigati

To explore the genomic underpinnings of opportunistic pathogenicity in section *Fumigati*, we performed long-read DNA sequencing, short-read DNA sequencing, and RNA sequencing for 35 species from across the section to infer high-quality *de novo* assemblies and gene annotations. Our assemblies contained 3,281-3,433 complete BUSCO genes (BUSCO completeness of 94.7-98.6% for the eurotiomycetes_odb10 set of 3,546 genes)^43^. We constructed a species phylogeny from the 3,195 single-copy BUSCO genes shared among 95% or more species (Figure 1), using *Aspergillus clavatus* (section *Clavati*) as an outgroup. We found that section *Fumigati* contains two major clades (each supported by 100% bootstrap support) hereby referred to as clade 1 and clade 2 (Figure 1). Interestingly, most clinically relevant species are found within clade 2 (Figure 1). Based on sequence divergence, *A. fumigatus* is the fastest-evolving species in the section. Additionally, *Aspergillus thermomutatus* appears as a sister to the rest of the section in our tree, contrasting trees inferred from the three marker genes typically used in *Aspergillus* taxonomic studies (i.e., beta-tubulin, calmodulin, and ITS)^44,45^.

**Figure 1:**
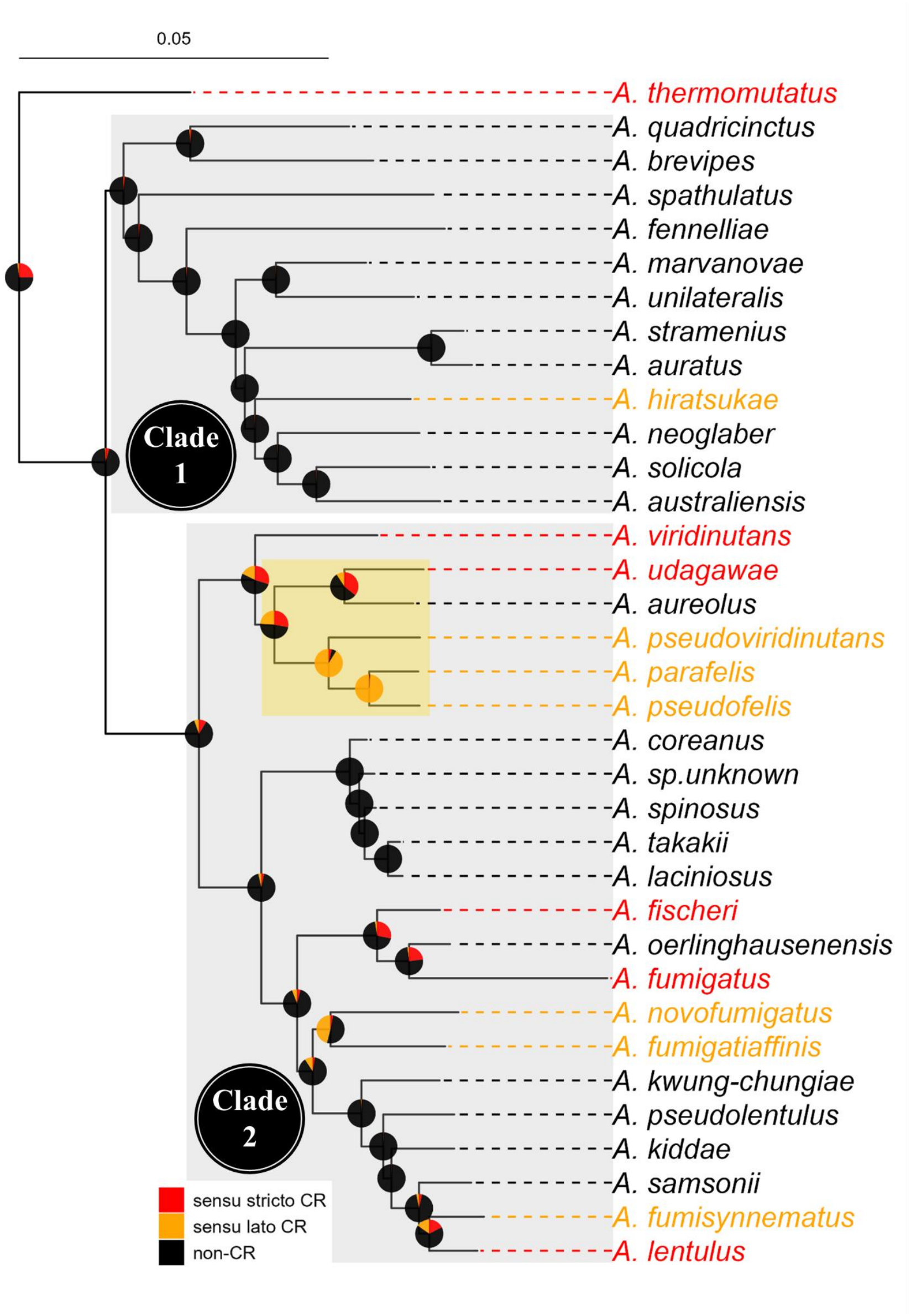
Multiple independent origins of clinical relevance in section *Fumigati*. Phylogeny inferred from maximum likelihood analysis of 3,195 BUSCO genes from 35 species in the section. Species names are colored by clinical relevance (CR); red: *sensu stricto* CR, orange: *sensu lato* CR, and black: non-CR. The two major clades (1 and 2) are highlighted in grey and labelled in their bottom-left corners. A third clade, highlighted in gold and nested within clade 1, is the only clade where CR is likely ancestral; in all other instances, CR transitions most likely occurred in terminal or external branches. *Aspergillus clavatus* (section *Clavati*) was used as an outgroup for the phylogeny but is not shown. The branch leading to the outgroup was excluded from the ancestral reconstruction as the large evolutionary distance between *Clavati* and *Fumigati* introduced uncertainty when reconstructing CR origins. The pie chart at each node shows the probability of non-CR, *sensu lato* CR, and *sensu stricto* CR in each ancestor.

#### Grouping species based on clinical relevance

Addressing the origins of opportunistic pathogenicity requires defining which species represent “true” pathogens. Establishing an accurate definition is challenging because fungi that can grow at human body temperature but are widely considered to be non-pathogenic can occasionally cause infections in human hosts whose immunity is severely weakened^1^; examples include the edible straw fungus *Volvariella volvacea*^46^, multiple *Saccharomyces* species^47^, and the shelf fungus *Gloeostereum cimri*^48^. Additionally, pathogenic fungal species can vary greatly in their virulence, adding further uncertainty^25^. Such variation is common in clades of closely related species, including section *Fumigati,* where multiple relatives of *A. fumigatus* cause thousands of infections annually^7^.

To capture the interspecific variation in clinical presentation, we grouped species by how frequently they were reported in 20 clinical studies that determined the cause of infection at the species level. Based on how many studies reported infections from one of the 35 species included in our study, we placed species into one of three clinical relevance (CR) groups: *sensu stricto* CR (species present in ≥30% of all studies)*, sensu lato* CR (species present in ≥2 studies), and not clinically relevant or non-CR (species present in ≤1 study) ( Supplementary Table 1).

#### Multiple origins of clinical relevance

We reconstructed the history of CR on the phylogeny of section *Fumigati* using a continuous-time Markov model of discrete trait evolution. We found that CR can be as easily gained as it can be lost, that CR most likely evolved 10 separate times, and that only one transition to CR was shared by two or more species; all other gains of CR occurred on external branches (Figure 1). Given that CR is a trait that only makes sense in the context of modern biomedicine, we interpret our inference that at least one origin of CR occurred in an ancient ancestor as the capability of ancestors of these fungi to mount opportunistic infections in immunocompromised, warm-blooded mammalian ancestors.

### Ecological presence does not explain variation in clinical relevance

#### Clinically relevant species have similar distribution ranges as non-clinical species

To test whether species’ geographical ranges are associated with CR, we first examined whether CR species differ from non-CR species in their predicted total geographic ranges. The geographic ranges of species in the section were inferred using a machine learning method that leverages known species occurrences with geological and climate information^14^. Based on information for 13 species (6 non-CR and 7 CR), we found that CR and non-CR species ranges were not significantly different (13.9 million km^2^ vs 16.4 million km^2^, respectively; Welch’s two-sample t-test, p-value: 0.6577) (Figure 2A, B); both groups exhibited wide ranges in their global distributions and occupied similar range size highs and lows (Figure 2B). Furthermore, the ranges of CR and non-CR species showed broadly similar environmental profiles across geological and climatic features (Supplementary Figure 1, Figure 2C); CR species were highly intermixed with non-CR species when sorted according to individual geological (e.g., clay content, fine soil particulate, soil pH) and climatic (e.g. humidity, temperature, and wind) features, suggesting the absence of major differences in the ecological niches between CR and non-CR species (Figure 2C).

**Figure 2:**
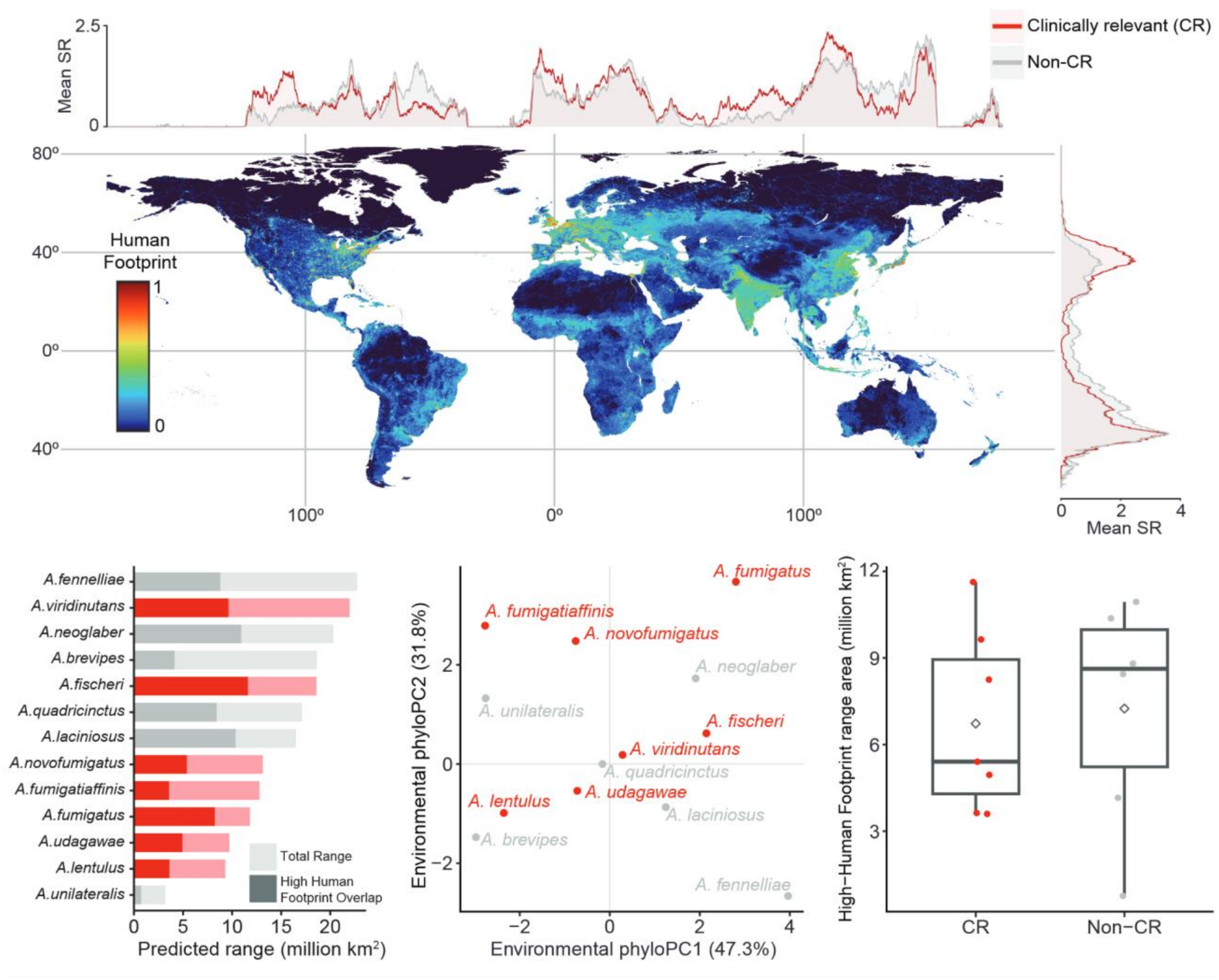
The predicted species ranges of clinically relevant species are similar to those of non-clinical species. (A) World map colored by human footprint. The density plots at the top and on the right of the map compare CR (red) and non-CR (gray) species ranges along longitudinal (top) and latitudinal (right) mean species-richness gradients. (B) Bar plots comparing the total species ranges (lighter shading) and the ranges that overlap high human footprint regions (darker shading) for select CR species (red bars) and non-CR species (gray bars). (C) Phylogenetic principal component analysis based on the predicted importance of geological and climatic features shows that CR species (red) and non-CR species (gray) overlap along both principal components. (D) Box plots comparing the ranges of CR species (red) and non-CR species (gray) in regions of high human footprint. Horizontal lines show group medians, boxes interquartile ranges, and diamonds group means (Welch’s two-sample t-test, p-value: 0.3826).

#### Clinically relevant and non-clinically relevant species are similarly present in densely populated areas

Infection opportunity is a key factor in the ecology of opportunistic pathogens. To test whether CR species are more commonly present in parts of the world inhabited by humans, we tested the degree of overlap that CR and non-CR species have with major population areas using human footprint^49^, a metric that combines land use, population density, and infrastructure, as a proxy. We found that CR and non-CR species exhibit similar degrees of overlap (Welch’s two sample t-test p-value > 0.05, Figure 2A, B, D), suggesting that both groups are similarly present in areas of high human density.

### Infection-relevant traits are evolutionarily labile and not associated with clinical relevance

#### Species in section Fumigati thrive at human fever temperatures

To examine thermotolerance across section *Fumigati*, we measured the mycelial growth area of each species after 96 hours at 30°C, 37°C (human body temperature), 40°C (human fever temperature), and 45°C (maximum growth temperature for mesophiles) (Figure 3A, B). Interspecific variation is high at every temperature (Figure 3A, B). At all but one temperature, *A. fumigatus* exhibits the greatest growth, only surpassed by *Aspergillus thermomutatus* at 30°C. Consistent with the taxonomic literature^50–55^, all but three species (*A. kwung-chungiae, A. stramenius,* and *A. auratus*) grow better at 37°C than 30°C. Surprisingly, 19/35 species grow better at 40°C than 30°C, suggesting that most species in the section thrive even at human fever temperatures. In contrast, every species except *A. spathulatus* grows much slower at 45°C, with nine species unable to grow (Figure 3A, B).

**Figure 3:**
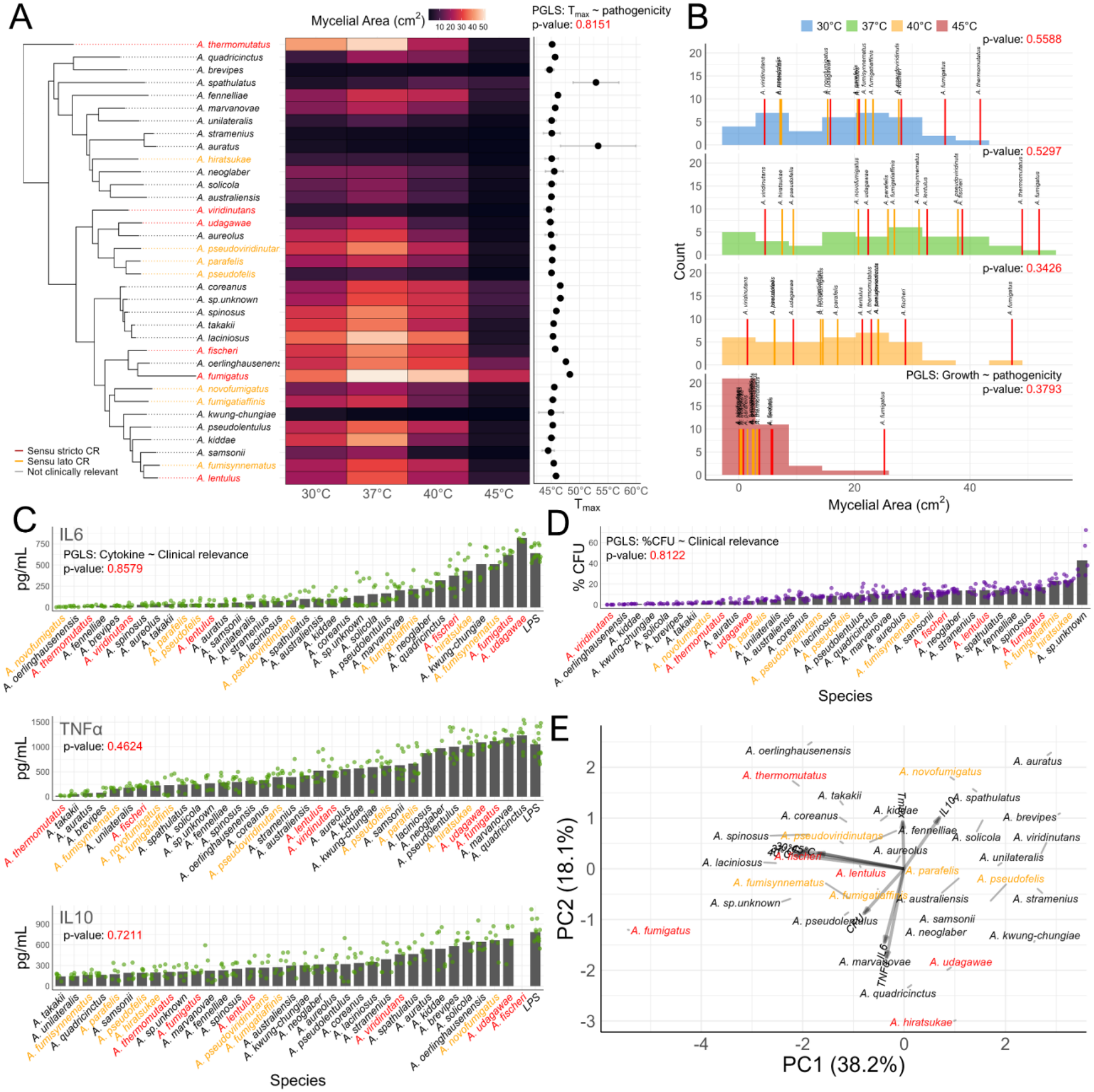
Clinical relevance (CR) is not associated with variation in infection-relevant traits. (A) Heatmap of radial growth at different temperatures with species arranged according to the species phylogeny. The calculated thermal maximum for each species is depicted on the right of the heatmap. Species names are colored by their CR: *sensu stricto* species are in red, *sensu lato* species are in orange, and non-CR species are in black. (B) Histogram of growth (in cm^2^) at each temperature. The placements of CR species are indicated by the red (*sensu stricto*) and orange *(sensu lato*) bars. (C) Levels of cytokine production (in pg/mL) by murine bone-marrow derived macrophages when exposed to species in section *Fumigati*. Bars depict the mean value while points are individual measurements. Panels depict the cytokines IL6 (top), TNFα (middle), and IL10 (bottom). (D) Bar graph depicting colony-forming unit (CFU) percentage relative to the initial inoculum after 24 hours in co-culture for each species. Significance values in panels A - D are for phylogenetic regressions between the traits shown and species CR. (E) Principal Components Analysis (PCA) of all infection-relevant traits measured in this study. Trait weights are indicated with arrows.

Using ancestral reconstruction, we find that the ability to grow at infection-relevant temperatures is ancestral to section *Fumigati*; however, the relative magnitude of growth at all temperatures differs between the two major clades (Figure 3A). Species in clade 1 grow significantly less, on average, than species in clade 2 (Welch’s t-test, p-value < 0.05) across all temperatures. Ancestral reconstruction suggests an increase in total growth capacity for a subset of species in clade 2, although individual species vary in how closely they follow this pattern (Pagel’s λ = 0.835 & Bloomberg’s K = 0.599; Supplementary figure 2). To better understand the growth rates of *Aspergillus* species in relation to temperature, we inferred the thermal maximum (T_max_) of each species by fitting its performance on each of the four growth temperatures to a quadratic model, which was the best-fitting growth model (Figure 3A, right). We find that T_max_ varies from 44°C to 53°C across species, averaging ∼46°C. Interestingly, the two species with the highest predicted T_max_ (>52°C), *A. spathulatus* and *A. auratus*, are both slow-growing (however, both have wide 95% confidence intervals due to their low total growth).

Clinical relevance was not significantly associated with growth at any of the temperatures tested nor with T_max_ (PGLS, all p-values > 0.05; Figure 3A, B). Notably, CR species in both the *sensu stricto* and the *sensu lato* groups display diverse growth rates. For example, both *A. hiratsukae* (*sensu lato* CR group) and *A. viridinutans* (*sensu stricto* CR group) have some of the lowest growth rates, whereas *A. fumigatus* grows the fastest in three of four temperatures (Figure 3A, B).

#### Macrophage response to conidia is not tied to clinical relevance

To evaluate variation in host immune activation as a response to species in section *Fumigati*, we measured the production of two pro-inflammatory cytokines, IL6 and TNFα, and one anti-inflammatory cytokine, IL10, in co-culture between conidia and bone-marrow derived murine macrophages (BMDMs) (Figure 3C). Levels of all three cytokines vary extensively across species; however, we find no statistical association between CR and cytokine production (PGLS, p-value > 0.05; Figure 3C). Notably, *A. fumigatus* and *A. hiratsukae* BMDM co-cultures consistently produce pro-inflammatory cytokines but have very low levels of anti-inflammatory cytokines. This contrast is not seen in other CR species. We find no association between CR and conidial survival in the presence of BMDMs (PGLS, p-value > 0.05) (Figure 3D). Notably, the species with the highest survival is strain CBS147334 (labeled as *A. sp. unknown*) from a yet-to-be-formally described *Aspergillus* species, with over 40% of its conidia surviving. The *sensu stricto* CR species *A. fumigatus*, *A. fischeri*, and *A. lentulus*, and the *sensu lato* CR species *A. hiratsukae*, are at the higher end of the survival spectrum (10%-20% survival) alongside many non-CR species; in contrast, most other CR species exhibit survival rates below 10% (Figure 3D).

#### A. fumigatus is an outlier in the phenotypic space of infection-relevant traits

To obtain a more comprehensive view of variation in infection-relevant traits and its relationship to CR across the section, we clustered species based on their variation profiles across all infection-relevant traits. Most species cluster together along both principal components (PCs), which jointly explain 56.3% of the observed variance. Notably, *A. fumigatus* does not cluster with the rest of the section along PC1 (Figure 3E). The rest of the CR species cluster haphazardly with other non-CR species along both axes.

#### Most infection-relevant traits are evolutionarily labile

To assess the extent to which infection-relevant traits reflect phylogeny, we applied several different metrics to calculate the phylogenetic signal of each trait (Table 1). We find that infection-relevant traits lack phylogenetic signal; the sole exception is growth at different temperatures (Table 1). While this absence of phylogenetic signal makes inference of ancestral states highly uncertain, it also suggests several infection-relevant traits are evolutionarily labile and can likely change quickly over short evolutionary timescales.

**Table 1.** Low to no phylogenetic signal for several infection-relevant traits. Phylogenetic signal measurements for CR traits with significance indicated by * p-value < 0.05, ** < 0.01, *** < 0.001. Abouheif’s C_mean_ is a nonparametric measurement of phylogenetic signal independent of tip lengths: -1 (related species share trait similarity at a lower rate than chance) to 1 (related species share trait similarity at a higher rate than chance); Moran’s I measures spatial autocorrelation of the tree with a trait using the same interpretation as Abouheif’s C_mean_; Blomberg’s K measures trait variance in relation to phylogenetic tree structure: K = 1 (Brownian motion [BM]), K < 1 (closely related species are less similar than expectations based on BM), and K > 1 (closely related species are more similar than expectations based on BM); Blomberg’s K* is similar to K, with variances normalized using the tree topology; Pagel’s *λ* is a maximum likelihood measure of phylogenetic signal under BM: *λ* = 1 (the trait is evolving in a phylogeny-dependent manner) vs. *λ* = 0 (the trait is evolving independent of phylogeny).

| **Trait** | **C<sub>mean</sub>** | ***I*** | **K** | **K<sup>\*</sup>** | ***λ*** |
|---|---|---|---|---|---|
| IL6 (pro-inflammatory cytokine) | -0.1827 | -0.03746 | 0.3741 | 0.394 | 5.416e-05 |
| Macrophage co-culture colony forming units | -0.1464 | -0.04254 | 0.2017 | 0.2345 | 4.523e-05 |
| IL10 (anti-inflammatory cytokine) | -0.05952 | -0.01867 | 0.3287 | 0.3981 | 5.137e-05 |
| TNFα (pro-inflammatory cytokine) | -0.1627 | -0.04405 | 0.3493 | 0.2719 | 4.229e-05 |
| Thermal maximum (T<sub>max</sub>) | 0.01593 | -0.03004 | 0.31 | 0.4106 | 0.4465 |
| Growth at 30°C | 0.2986** | 0.09023** | 0.7082** | 0.7884** | 1.046** |
| Growth at 37°C | 0.2754** | 0.09238** | 0.6303* | 0.7489** | 1.037** |
| Growth at 40°C | 0.2671** | 0.09199** | 0.5237* | 0.6856** | 0.8574* |
| Growth at 45°C | 0.3776** | 0.06658** | 0.6131* | 0.8132** | 1.036** |

### Chemical profiling reveals a connection between thermal shift and clinical relevance

Secondary metabolites produced by *Aspergillus* species are important in both ecological and disease contexts^56^. To capture the diversity of SMs produced by section *Fumigati*, we used high-performance liquid chromatography coupled with high-resolution electrospray ionization mass spectrometry on extracts from 34 species at 30°C and 37°C (*Aspergillus udagawae* was omitted due to poor growth). We find a total of 67 compounds produced in at least one growth temperature (Figure 4A). Two of these compounds, Cyclo (Pro-Phe) and Cyclo (Pro-Leu), are ubiquitously produced by all species at both temperatures; both have antifungal and bacterial quorum sensing activity^57,58^ (Figure 4A). Of the 34 species examined, 19 produce fewer compounds at 37°C than at 30°C, 7 produce equal numbers, and 8 species produce more compounds at 37°C (Supplementary Figure 3 B,C, Figure 4A). Species vary widely in the total number of compounds produced, ranging from 24 compounds in *A. quadricinctus* to 7 compounds in *A. aureolus* (Figure 4A).

**Figure 4:**
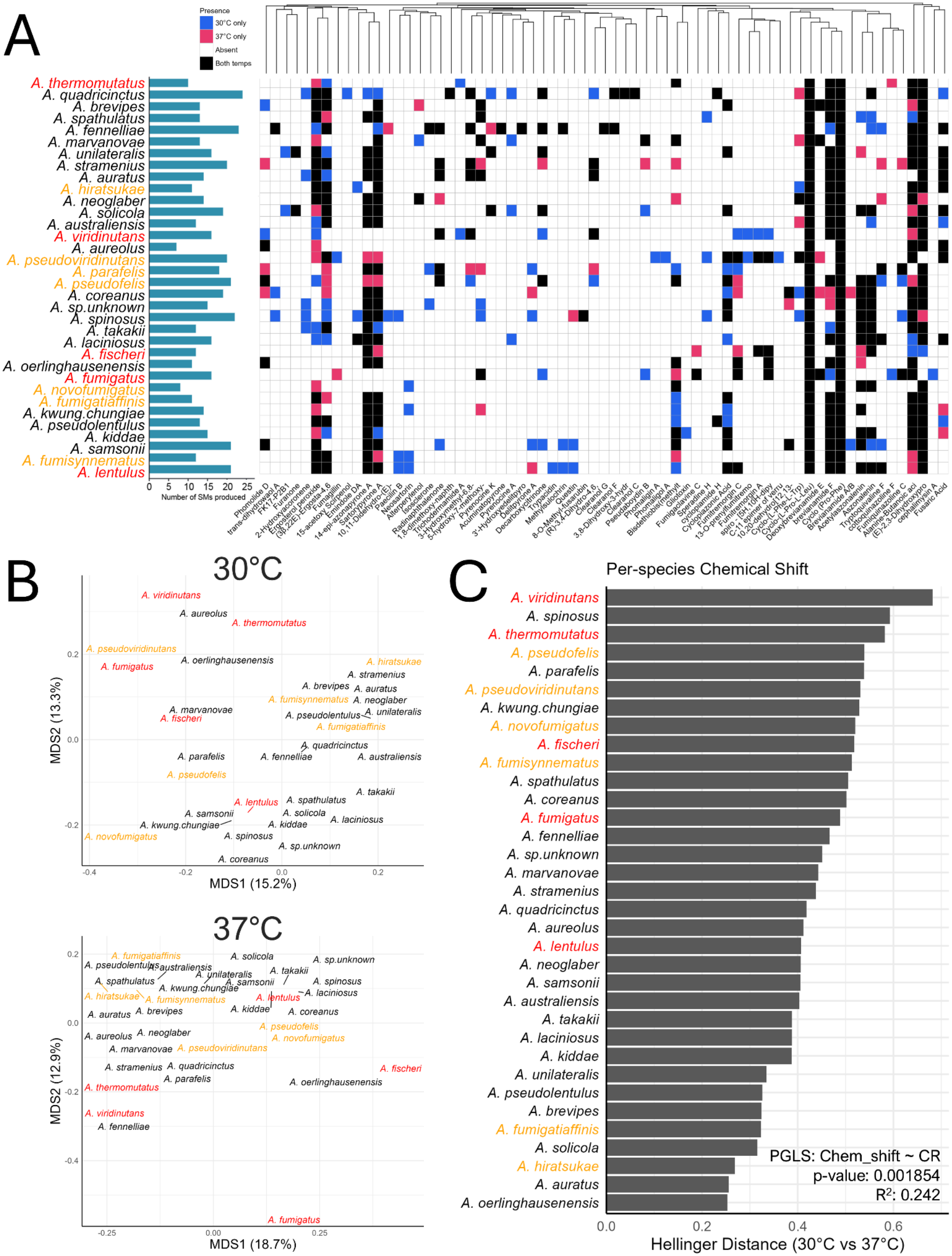
Clinically relevant species exhibit larger shifts in their chemical profiles between 30°C and 37°C. (A, left) Bar plot depicting the total number of chemical compounds detected from each species. (A, right) Compounds produced by each species are colored by growth temperature, red: 37°C, blue: 30°C, and black: both. Compounds are clustered at the top by their chemical similarity. (B) Multidimensional scaling (MDS) plots depicting species’ chemical relationships with compounds produced at 30°C (top) and 37°C (bottom). (C) Bar plot illustrating the temperature-induced chemical shift per species (measured using the Hellinger distance) between 37°C and 30°C. Values closer to one imply complete dissimilarity between chemical profiles between temperatures. The phylogenetic regression used to associate chemical shift with CR is depicted in the bottom right of the figure (p-value: 0.00185, R^2^: 0.242).

#### Aspergillus fumigatus is an outlier in chemical space

To test whether the total number of compounds detected from each species is associated with CR, we performed a PGLS at both temperatures. We do not find a relationship between CR and the number of compounds at 30°C (p-value: 0.189); however, we find a weak association at 37°C (p-value: 0.038, R^2^: 0.099; Supplementary Figure 3A, B). To further evaluate species-specific chemical profiles, we established chemical fingerprints for each species by summing and scaling Morgan fingerprints per compound at both temperatures. We then used multidimensional scaling to examine whether species clustered by CR at each temperature (Figure 4B). At 30°C, the chemical profiles of many CR species are separated from those of most non-CR species along PC1, with *A. fumigatus* separating furthest along PC1. Similarly at 37°C, most species cluster together in both PCs; however, *A. fumigatus* remains separated from the majority of the species on PC2 and the closely related *A. fischeri* is similarly separated on PC1 (Figure 4B). Notably, *A. oerlinghausenensis* also separates on PC1, suggesting that *A. fumigatus* and its two closest relatives all occupy distinct chemical spaces at 37°C.

#### Clinical relevance is associated with shifts in species’ chemical profiles between 30°C and 37°C

Seeing the different distributions of species’ chemical profiles at each temperature, we became interested in understanding how chemical profiles shift between the two temperatures. We find a significant association between chemical shift and CR (PGLS, p-value: 0.0018, R^2^: 0.242; Figure 4C). CR species under both *sensu lato* CR and *sensu stricto* CR tend to experience larger shifts in their chemical profiles between temperatures than their non-CR relatives. Interestingly, this association is not related to the total turnover of compounds produced at either temperature, as CR is not significantly associated with the net change of total chemical compounds (PGLS, p-value: 0.995; Supplementary Figure 3C).

We also examined the directionality of chemical profile shifts in multivariate space. We find that *sensu lato* CR species significantly shift their chemical profiles in a similar direction (Rayleigh test, p-value: 0.0064, circular variance of 0.2). In contrast, the chemical profile shifts of both *sensu stricto* CR species (Rayleigh test, p-value: 0.11, circular variance of 0.33) and non-CR species (Rayleigh test, p-value: 0.699, circular variance of 0.87) show no directional shift. The lack of directionality in *sensu stricto* CR species likely reflects the small number of species included and the opposing directions of *A. fumigatus* and *A. fischeri* on PC2 (Supplementary figure 3E). Notably, CR species vary along both PC1 and PC2 whereas non-CR species vary along PC2 more than along PC1 (t-test, p-value: 0.015; Supplementary figure 3D, E), further suggesting that the temperature-associated chemical profile shifts of CR and non-CR species are distinct.

### Genomic traits do not distinguish clinically relevant species

Genome sizes in section *Fumigati* averaged 31 MB with only one species, *A. spathulatus*, diverging more than two standard deviations from the mean due to a large reduction in its genome size (Figure 5). Using Orthofinder, we grouped genes into a total of 26,785 gene families; of those, 5,539 are conserved across all 35 species (core), 10,550 are conserved in at least two species, but lack universal conservation (accessory), and 10,696 are present only in a single species (singletons) (Figure 5, middle). The average Jaccard similarity of total gene presence/absence between species is 0.898 (median of 0.91), indicating high gene family conservation across the section.

**Figure 5:**
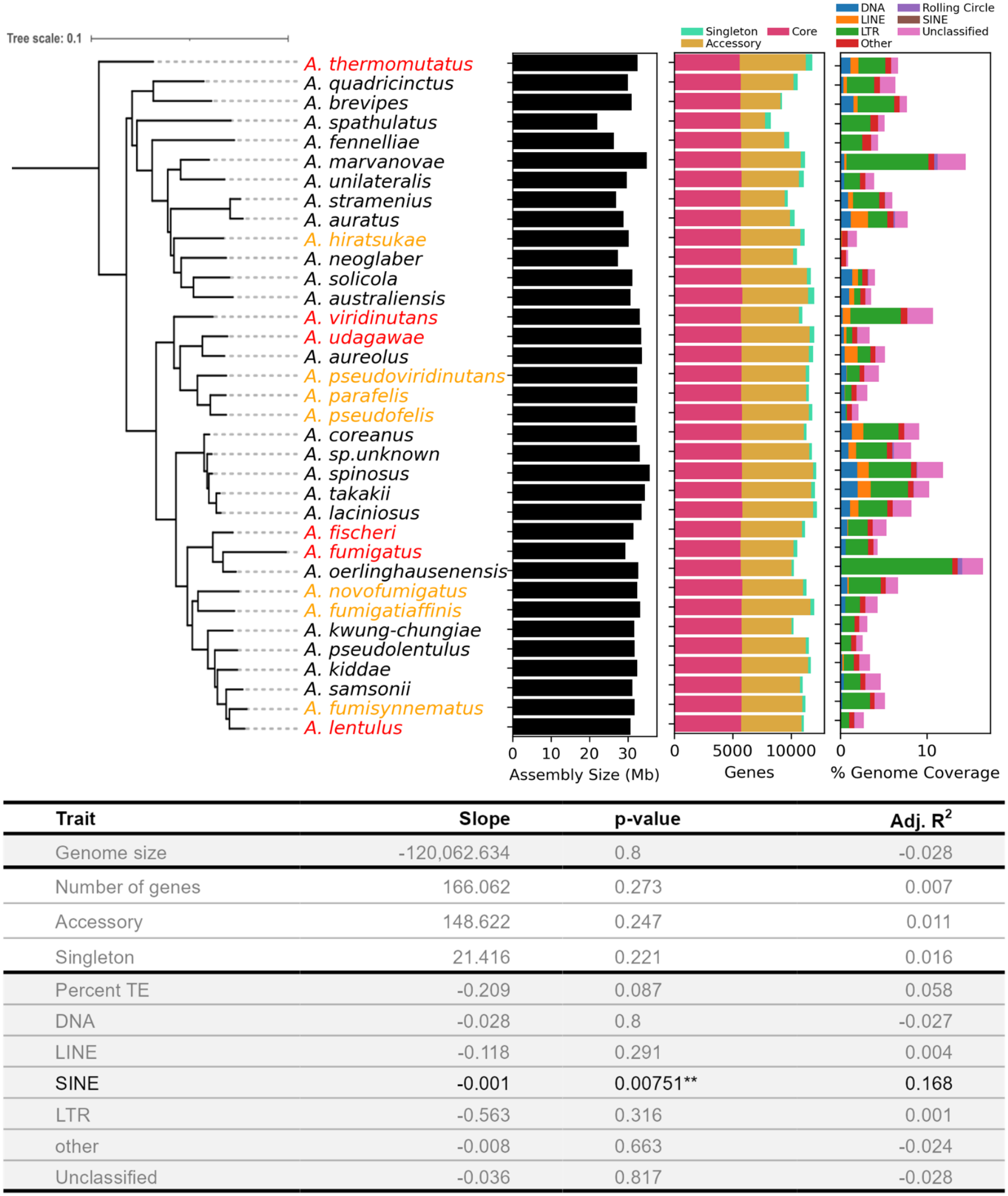
Genome variation across *Aspergillus* section *Fumigati* is not associated with clinical relevance. (Middle right) Assembly sizes for each species reported in base pairs x 10^7^. (Middle left) A bar graph depicting gene number, colored by section-wide pangenome values with core genes (present in all species) in cranberry, accessory genes (present in >1 & <34) in gold, and singleton genes (present in one species) in aquamarine. (Right) Bar graphs representing the percentage of each genome composed of transposable elements (TEs), colored by TE class. (Bottom) Table depicting coefficients for each phylogenetic linear regression testing association between clinical relevance and various genome statistics; significance is indicated by: * p-value < 0.05, ** < 0.01, *** < 0.001.

Variation in transposable element (TE) content often contributes to genome size variation between fungal species^59^. We find that the percentage of each genome accounted for by TEs varies across the section and is significantly associated with genome size (PGLS p-value: 0.007505, R^2^: 0.173). Notably, *A. marvanovae* and *A. oerlinghausenensis* both have the highest TE content of the section at 14.4% and 16.5%, respectively; at the other extreme, the TE content of *A. neoglaber* is below 1% (Figure 5, right). The largest expansions appear to be driven by long terminal repeat (LTR) TE expansions, only one of which occurs in a CR species, *A. viridinutans*.

Obligate pathogens can have reductions in genome size and gene number relative to their non-pathogenic relatives, due to specialization^60^. Conversely, opportunistic pathogens do not typically differ from their non-pathogenic relatives^61,62^. We tested associations between CR and genome size, pangenome composition, and total TE content, and found that none are significant (PGLS, p-value > 0.05; Figure 5). Furthermore, we do not find any gene families shared exclusively by either all *sensu lato* or all *sensu stricto* CR species. CR has a weak association with the presence of short-interspersed nuclear element (SINE) transposons (PGLS p-value: 0.007509, R^2^: 0.1683); only one *sensu stricto* CR species, *A. udagawae*, contains SINEs in its genome (Supplementary Figure 5).

### Virulence-associated gene families cluster by species phylogeny

#### Patterns of virulence-associated gene conservation reflect phylogenetic relationships

While gene family content is generally highly-conserved, key genes involved in *A. fumigatus* virulence have been previously shown to vary across species in section *Fumigati*^25,38,63^. We find these 207 virulence-associated genes^64^ group into 201 gene families, with 4 gene families containing multiple virulence-associated genes. Across all species, 136 (66%) gene families are present. The 65 variable gene families are primarily dominated by genes with Gene Ontology (GO) functions related to secondary metabolism, monocarboxylic acid catabolism, amino acid metabolism, and lipid metabolism (Supplementary Figure 6). The gene family with the lowest presence, the nonribosomal peptide synthetase *Afu6g12050* (*pesL*) required for the biosynthesis of the SM fumigaclavine in *A. fumigatus*^65^, is found in 11 (31.4%) species (Figure 6). Interestingly, species in clade 1, which contains very few CR species, have fewer virulence-associated genes in their genomes than species in clade 2, which contains most CR species.

**Figure 6:**
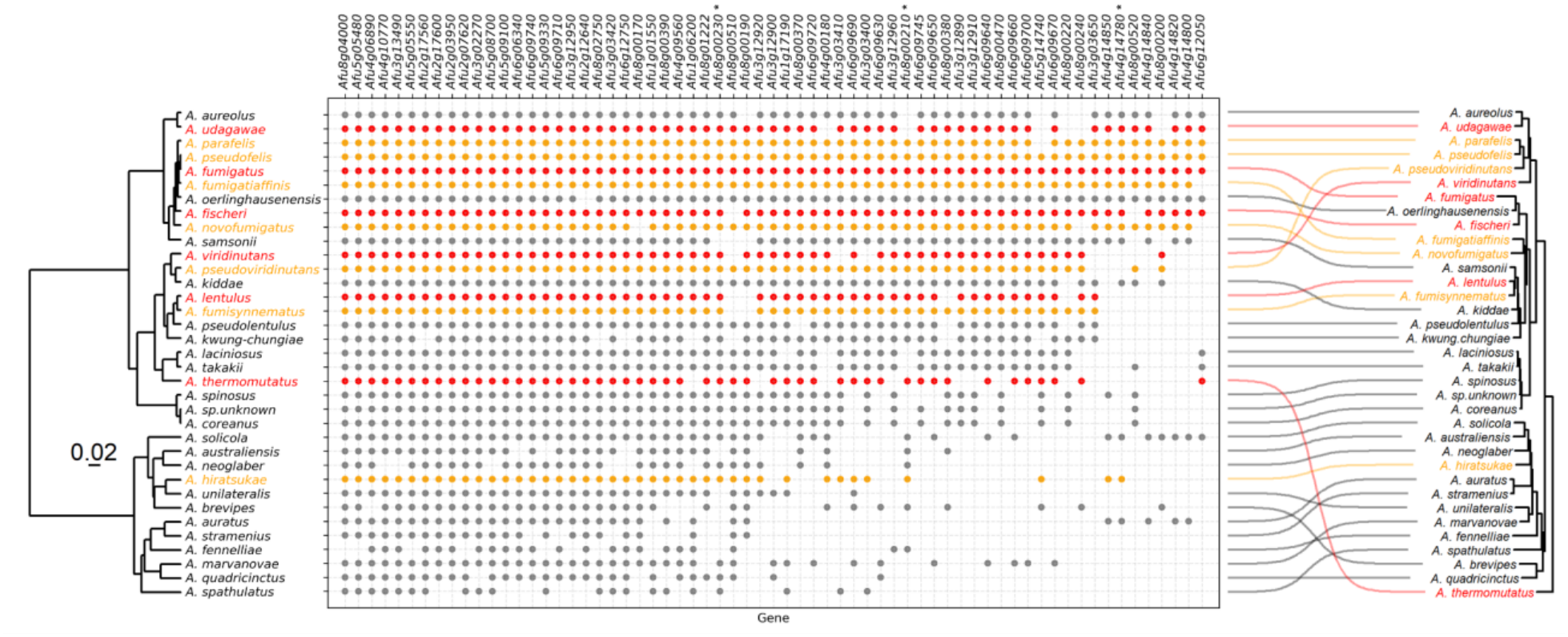
The distribution of variable virulence-associated gene families reflects the phylogeny of section *Fumigati*. A plot depicting the presence or absence of virulence-associated genes (based on their study in *A. fumigatus*) across section *Fumigati*. Only the 65 gene families that vary in their presence/absence across the section are shown. Species are organized by hierarchical clustering based on their virulence-associated gene repertoire. Gene presence is indicated by dots. Species and gene presence dots are colored by clinical relevance. Gene names are reported using *A. fumigatus* nomenclature. (Right) A tanglegram compares the hierarchical clustering of virulence-associated gene presence/absence (tree on the left) to the species phylogeny (tree on the right) (Entanglement=0.103, cophenetic correlation=0.732, normalized quartet distance=0.401). Genes with asterisks represent gene families that contain multiple virulence-associated genes.

To further understand the connection between virulence-associated genes and CR, we hierarchically clustered species based on their patterns of gene presence/absence in the 65 variable gene families and compared this phenogram to the species phylogeny (Figure 6). We find that the two trees are broadly similar, suggesting that variation in virulence-associated gene repertoire largely reflects phylogeny (Entanglement = 0.103 & cophenetic correlation = 0.732). For example, both trees recover clades 1 and 2. However, some relationships near the tips differ; for example, the clade of *A. viridinutans*, *A. pseudoviridinutans*, and *A. kiddae* (Figure 6, left) is split in the phenogram (Figure 6, right). To quantify the discordance, we tested whether the patterns suggested by all possible quartet combinations of species agreed or disagreed between the trees; we find that 40% of the quartets differ, suggesting that patterns of virulence-associated gene conservation do not fully reflect phylogenetic structure. Interestingly, CR species cluster better in the phylogeny (parsimony retention index: 0.5, p-value: 0.01) than in the virulence-associated gene phenogram (parsimony retention index: 0.42, p-value: 0.052).

### Increased biosynthetic potential in the clinically relevant clade

Measured SM diversity is affected by growth conditions, making it difficult to assess the full chemical potential of any individual isolate; however, the chemical potential of isolates can be inferred by evaluating BGCs involved in SM production. To assess the SM biosynthetic potential of section *Fumigati*, we predicted BGCs using a combination of antiSMASH^66^, fai^67^, and diamond blast^68^. Using two confidence levels for BGC presence (“putative” BGCs have 50% of the expected genes with 70% gene identity, and “present” BGCs have 80% of the expected genes with 80% gene identity, based on prior work^69^ and threshold testing), we find that the genomes of species in clade 1 contain significantly fewer BGCs than those in clade 2 (t-test, p-value: 4.5*10^-6^, Figure 7). However, the relationship is not significant when corrected for phylogeny (PGLS p-value > 0.05; Figure 7) due to the very high phylogenetic signal for the total number of BGCs (Pagel’s lambda: 1.024; Figure 7). Ancestral state reconstruction suggests an expansion of the BGC repertoire in clade 2 and a reduction in clade 1 (Figure 7). Changes in BGC repertoire are also notable near the tips of the phylogeny, as seen in the large reduction in *A. fumigatus* and the expansion in *A. brevipes*. Finally, none of the individual BGCs are significantly associated with CR (PGLS, Benjamini-Hochberg adjusted p-value > 0.05), which is not surprising given that many of the BGCs known for their impact on *A. fumigatus* pathogenicity (i.e. gliotoxin, neosartorin, and fumitremorgin) are present in non-CR species^41,70^.

**Figure 7:**
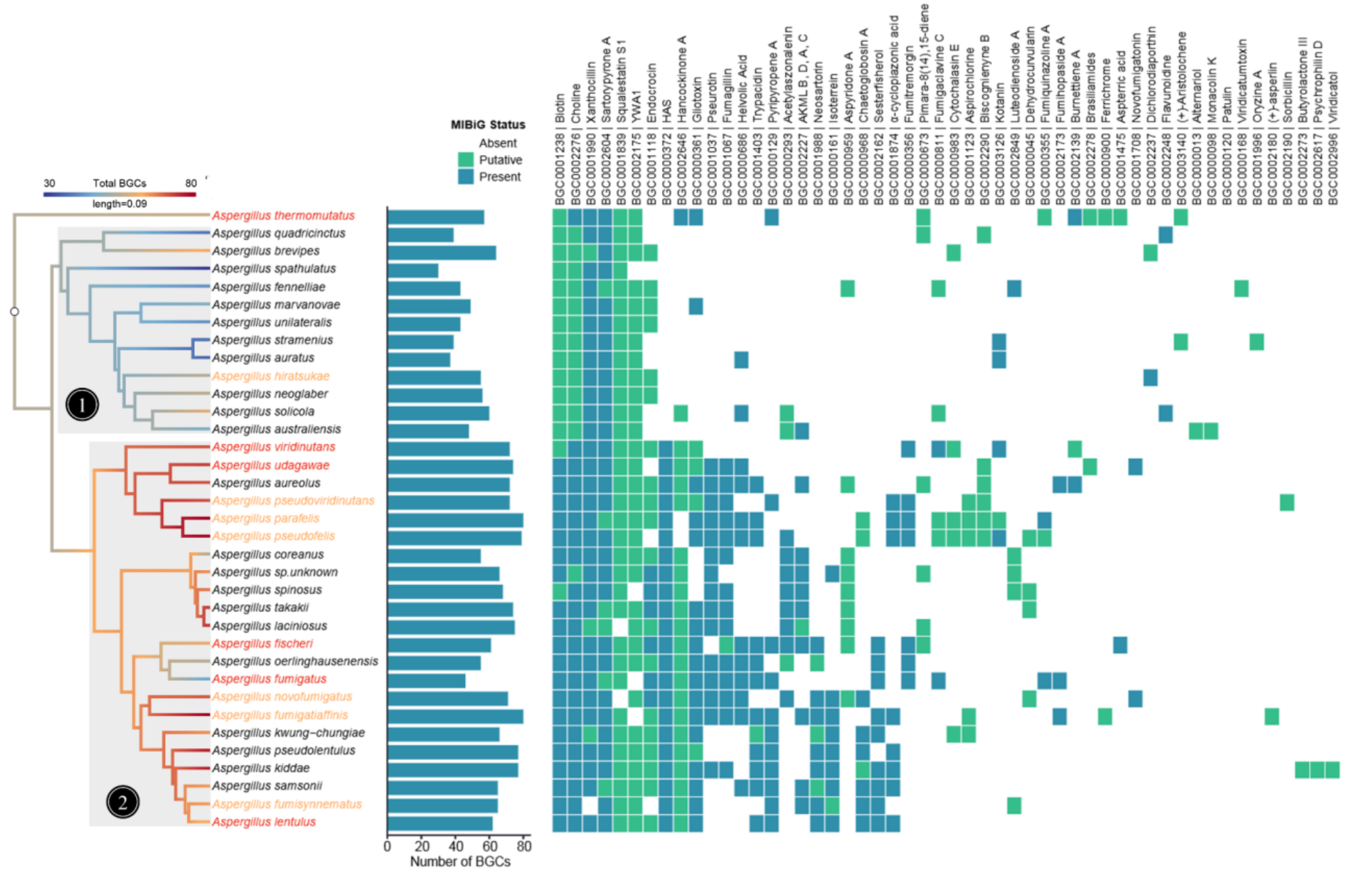
More putative biosynthetic gene clusters are found in the CR-rich clade. (A, left) The branches of the species phylogeny are colored by inferred ancestral state estimates of biosynthetic gene cluster (BGC) repertoire, using the total number of BGCs (i.e., BGCs identified from MIBiG + BGCs predicted by antiSMASH). Phylogenetic signal measurements for the total number of BGCs: Pagel’s λ - 1.024, p-value < 0.00001 and Blomberg’s K - 1.225, p-value < 0.0001. The open circle represents the root with an estimated 55 BGCs (with a 95% confidence interval from 40 - 70 BGCs). Clades 1 and 2 are highlighted in grey. (Middle) Total number of BGCs. (Right) A binary presence / absence plot depicting BGCs identified across section *Fumigati* that match an annotated BGC in the MiBiG database. BGC presence is colored by confidence of inference: Green: Putative, at least 50% gene conservation and 70% identity match; and Blue: Present, at least 80% gene conservation and 80% identity match.

### Sizes of numerous gene families involved in biosynthesis of secondary metabolites are associated with clinical relevance

Variation in gene family size can directly impact pathogenicity and host range in fungi^71–74^. To explore the relationship between gene family size and CR, we modeled the differences in gene family size across species using Bayesian regressions^75^. We find 277 candidate gene families with CR associations, of which 217 are positively associated and 60 are negatively associated (Figure 8A, B). The 217 positively associated gene families are enriched for multiple secondary metabolism-related GO terms; we find no GO term enrichment for the 60 negatively associated genes. Notably, several virulence-associated genes involved in the biosynthesis of the SMs are positively associated with CR: fumitremorgin and verruculogen (*Afu8g00230*:*ftmF*, *Afu8g00240*:*ftmG*, *Afu800210:ftmPT1*, *Afu800250:ftmPT2*), pyripyropene (*Afu6g13945:pyr9*, *Afu6g13980:pyr6*, and *Afu6g13990:pyr7*), neosartoricin (*Afu7g00150:nscC*, *Afu7g00170:nscD*, and *Afu7g00180:nscE*), fumagillin (*Afu8g00480:fmaF*), gliotoxin (*Afu6g09690*:*gliG*, *Afu6g09670*:*gliC*, *Afu6g09650*:*gliJ*, *Afu6g09745*:*gliH, Afu6g09630*:*gliZ*, *Afu6g09660*:*gliP*, *Afu6g09640*:*gliI*, and *Afu6g09700*:*gliK*), and siderophores (*Afu3g03400:sidF*, *Afu3g03390:sidJ*, *Afu3G12900:hasB*, *Afu3G12940:hasF*, *Afu3g03440:mirD*, and *Afu3g3660:estB*). Additionally, the lectin *Afu5g14740* (*fleA*), noted for its importance in conidial adherence^76^, is also positively associated. The signal for many of these genes is primarily driven by variation in gene presence /absence, and only occasionally driven by variation in gene number (Figure 8A). These 277 gene families are stable to leave-one-out testing but were not significant in phylogenetic permutation tests due to the close evolutionary relationships between species in the section and the fact that most CR species are in clade 2, while most non-CR species in clade 1. While it is plausible that some of these gene families are associated with the trait by chance, prior studies have implicated many of them with pathogenicity in *A. fumigatus* (see below); thus, we consider them as candidates for association with CR.

**Figure 8:**
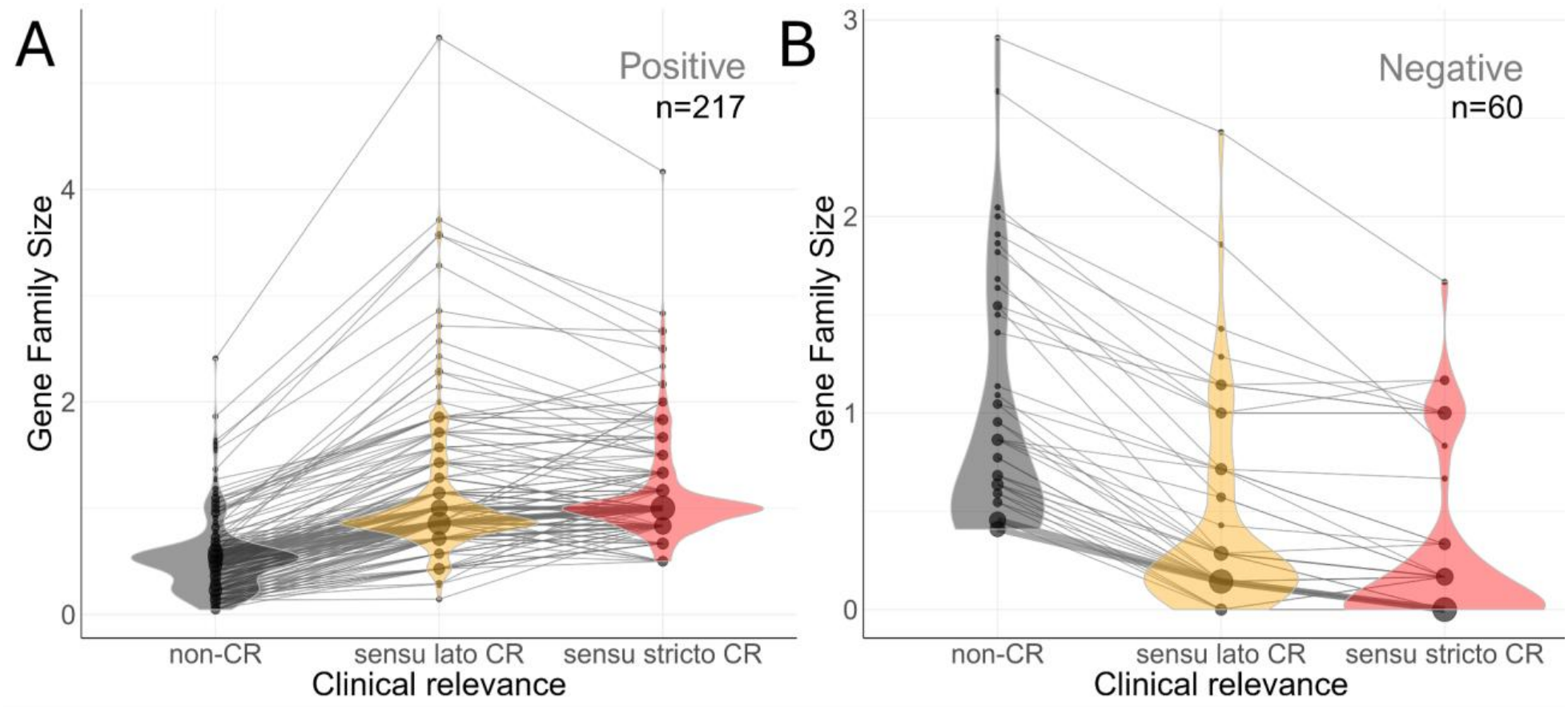
Size of metabolic gene families is significantly associated with clinical relevance. Violin and binary-bubble plots depict the average gene family sizes that positively (A) and negatively (B) associate with CR across the three CR groups (non-CR species, *sensu lato* CR species, and *sensu stricto* CR species). Circles represent the per-species average number of genes within a gene family. Lines depict changes of gene family size between CR groups. Violin plots are colored by CR group, black: non-CR, orange: *sensu lato* CR, and red: *sensu stricto* CR.

### Genes experiencing shifts in the strength of natural selection in CR species are involved in gene regulation, stress resistance, and iron metabolism

We next sought to identify protein-coding genes experiencing shifts in the strength of natural selection between CR and non-CR species using the Hyphy RELAX framework^77^ (Supplementary figure 7A). The shift in the strength of natural selection is captured by a single parameter k; values of k > 1 indicate intensification of the strength of selection in CR species relative to non-CR species and values of k < 1 indicate relaxation (Figure 9A). Importantly, the k parameter is applied to all sites, regardless of whether the site is experiencing negative selection, neutrality, or positive selection, enabling us to capture shifts in the strength (but not the mode) of selection.

**Figure 9:**
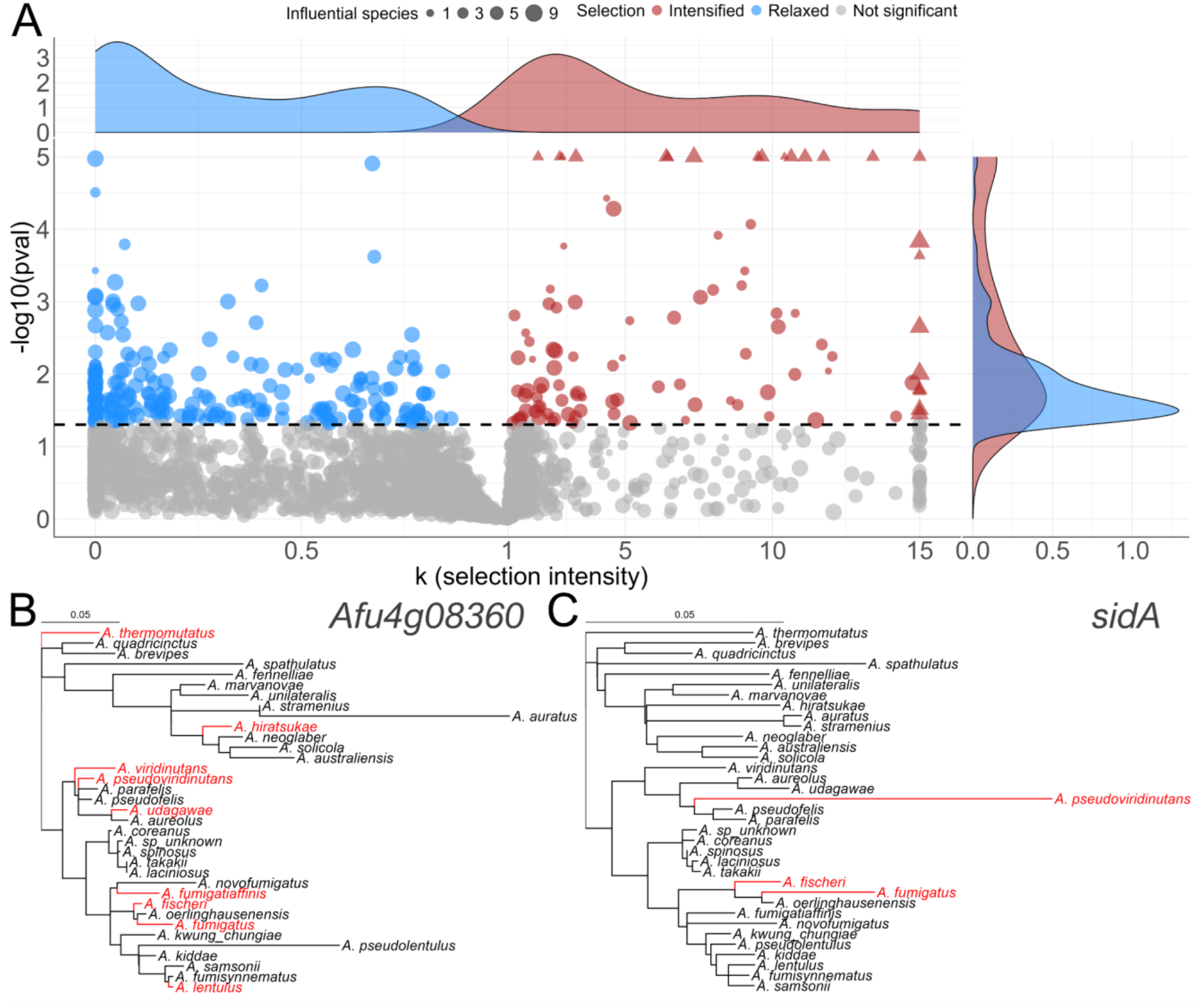
Genes whose selection strength relaxes typically do so in many CR species, while genes whose strength of selection intensifies do so in fewer CR species. (A) Volcano plot depicting genes whose strength of selection relaxed, intensified, or did not change. Dots indicate genes that were tested for evidence of selection. Dot size denotes how many species had evidence ratios > 1. Dot color indicates whether genes are under relaxed (blue), intensified (red), or similar (grey) selection between CR and non-CR species. The dotted line depicts the significance cutoff for determining a difference in selection between CR and non-CR species. Triangular dots have values exceeding those of the plot window. Density plots display the distribution of genes with shifted selection. The x-axis is scaled differently for ease of parsing both intensification (right, red colored) and relaxation (left, blue colored). (B) The relaxed *Afu4g08360* gene tree is used to serve as a reference for genes with broad CR support. (C) The intensified *sidA* gene tree is used as an example of genes with a few, highly-influential (ER > 1) species.

We tested 5,192 single-copy genes where at least 30/35 species, including ≥7 CR species, were represented. We find 263 genes with evidence of shifts in the strength of selection (k != 1) in CR species (likelihood ratio test, Benjamini-Hochberg adjusted p < 0.05 *H*_0_: *k* = 1). 81 (31%) genes experienced intensified selection (k > 1; Figure 9A, right) and 182 (69%) genes experienced relaxed selection (k < 1; Figure 9A, left). Examining the proportions of each intensified gene measured under each mode of selection, we find five genes with no evidence of positive selection (i.e., *ω* ≤ 1 for all sites) and lower weighted average ω in CR vs. non-CR species (Supplementary figure 7A, B). Notably, three of these genes (*Afu3g06010*, *Afu2g08540*, and *Afu3g10620*) have putative roles in RNA regulation.

Examination of variation in evolutionary rates between species in individual gene phylogenies estimated by RELAX suggest that shifts in selection are driven by a few CR species in some genes and by many CR species in others. To understand whether shifts in selection typically affect all CR species or just a subset, we used evidence ratios (ER), likelihood scores for non-neutral models, for each species as a heuristic; genes with ER > 1 in ≥ 5 CR species were considered to exhibit broad shifts (Figure 9B), whereas genes with ER > 1 in < 5 CR species were considered to exhibit narrow shifts (Figure 9C). Strikingly, we find that shifts in 175/182 (96%) relaxed genes are broad (Figure 9A), whereas shifts in 47/81 (58%) intensified genes are narrow (Figure 9A).

#### Relaxed genes are involved in broad, infection-relevant pathways

Genes under broad relaxed selection are enriched for nucleic acid and RNA binding and include notable genes involved in: chitin synthesis (*Afu1g12040:chs7* and *Afu8g00700:chi2*), gliotoxin regulation (*Afu3g09670: oefC*), primary metabolism (*Afu3g08930:sedC*, *Afu4g11800:alp1*, *Afu2g11260:luA*, *Afu2g14540:AA9A*, and *Afu4g07850:AA9_B*), DNA-mismatch repair (*Afu3g09850:mshA*), development (*Afu5g03080*:*aspC*), and multiple genes involved in transcriptional regulation (*Afu1g16800:ysh1*, *Afu4g08360:med8*, *Afu4g08110:mef1*, and *Afu2g10640:adaB*). Of the few genes under narrow relaxed selection, the ergosterol pathway sterol-desaturase *Afu2g00320* (*erg3*) and the HOG regulatory gene Afu4g03190 (*tpsC*) are represented in three and four species, respectively.

We do not find enrichment in specific functional categories for genes that experienced intensified selection; however, many notable genes are present. Interestingly, two genes are under intensified selection across all CR species: the metacaspase *Afu3g14140* (*casB*) and the hypothetical protein *Afu7g01250*, implicated as a member of an uncharacterized BGC^78^. Other broadly intensified genes include those involved in oxidative stress resistance (*Afu2g15950*:*yap2*), primary metabolism (*Afu2g13800* and *Afu1g06930*), antifungal drug efflux (*Afu3g07810*:*sdh1*), the iron-dependent gene responsible for producing the compound deoxyphomenone and a translation elongation factor (*Afu4g09100*:*dph4*), and the gene *Afu4g04820* (*erg25B*) involved in ergosterol biosynthesis and known pathway for voriconazole resistance^78^. Genes with narrow representation are involved in metabolism (*Afu3g07220* and the iron-dependent *Afu6g12930:acoA*), cell wall stability (*Afu5g10760*: *mnt1*), ROS resistance and hyphal morphology (*Afu1g04330*:*cdc42*), melanization-associated endosomal protein trafficking (*Afu2g05740*:*mvp1*), epigenetic regulation (*Afu5g03130*:*hat2* and *Afu1g07570*), and siderophore synthesis (*Afu2g07680*:*sidA*).

## Discussion

By investigating the repeated evolution of opportunistic fungal pathogenicity in a clade composed of close relatives that vary widely in their clinical relevance, we find that traits necessary for infection likely evolved in a stepwise fashion, with key traits like thermotolerance (Figure 3A, B) and production of select secondary metabolites (Figure 4) shared by the majority of both CR and non-CR species, leading to the inference that they evolved early in the diversification of section *Fumigati*. What appears to underlie the observed variation in CR is extant variation of traits involved in immune recognition, chemical regulation, and cellular homeostasis (Figures 3C, D; 4; and 9).

We generated and leveraged extensive genomic, ecological, chemical, and phenotypic data for 35 species in a fungal clade composed of pathogens and non-pathogens, making our evolutionary examination of how pathogenicity evolved the most comprehensive, to our knowledge, for any fungal lineage. The rich set of raw data and results that we have generated open the door for further exploration of CR evolution. With a robust phylogeny (Figure 1), the evolutionary history of additional infection-relevant traits can be reconstructed and examined vis-a-vis the evolution of the traits we examined, providing further resolution of the evolutionary steps of pathogenicity. Follow up studies can dissect the functional implications of genetic associations (e.g., in gene family size and/or the strength of natural selection) with CR for genes or genetic pathways of interest. For example, changes in cell wall architecture through the relaxation of the strength of selection in genes associated with chitin synthesis and ergosterol synthesis could be dissected and the functional implications of these changes on pathogenicity, immune recognition, or even antifungal drug resistance, tested.

Our study also provides a novel view of the repeated evolution of fungal pathogenicity by integrating ecological forecasting across an entire fungal lineage. Our discovery that species ranges overlap similarly with human footprint between CR and non-CR species (Figure 2) raises interesting questions about the role of ecology in infection incidence. Species presence in a region is likely only part of the story, as spore abundance and aerosolization directly influence the probability of infection^79^. Previous small-scale studies in regions where *A. fumigatus* and *A. fischeri* are both present have shown that *A.fumigatus* spore abundances are notably higher, possibly contributing to the variation in their infection rates^80^. Furthermore, studies mapping finer scale distributions of *A. fumigatus* in specific regions are beginning to provide valuable insights into factors contributing to the species’ presence and antifungal resistance in individual countries^81,82^. Generation of similar finer scale distribution maps for additional species of varying CR could easily be integrated into the projections of environmental distributions we provide here, further increasing our understanding of pathogen distributions and their ecological drivers. Furthermore, studies of aspergillosis find that host sex, age, and socioeconomics are important considerations in disease susceptibility, adding further nuance to the overlap of pathogens with human footprint^83^. Combining species and human population distribution maps, with the development of mathematical demographic models of disease, would provide invaluable insights into the global epidemiology of aspergillosis.

The stepwise emergence of opportunistic pathogenicity that we observe in *Aspergillus* appears to have also occurred in other lineages of fungal pathogens (Figure 10). For example, all extant, thermotolerant species of *Cryptococcus* yeasts cause opportunistic infections^12,94^, suggesting that the evolution of thermotolerance, a key functional trait necessary for pathogenicity, occurred at the same time as the evolution of pathogenicity. However, the genes necessary for polysaccharide capsule biosynthesis and melanin production, both key traits for *Cryptococcus* pathogenicity^91^, originated earlier since they are also present in the sister clade of *Cryptococcus*, *Kwoniella*, while even more distantly related species have been shown to produce capsule polysaccharides^95^.

**Figure 10:**
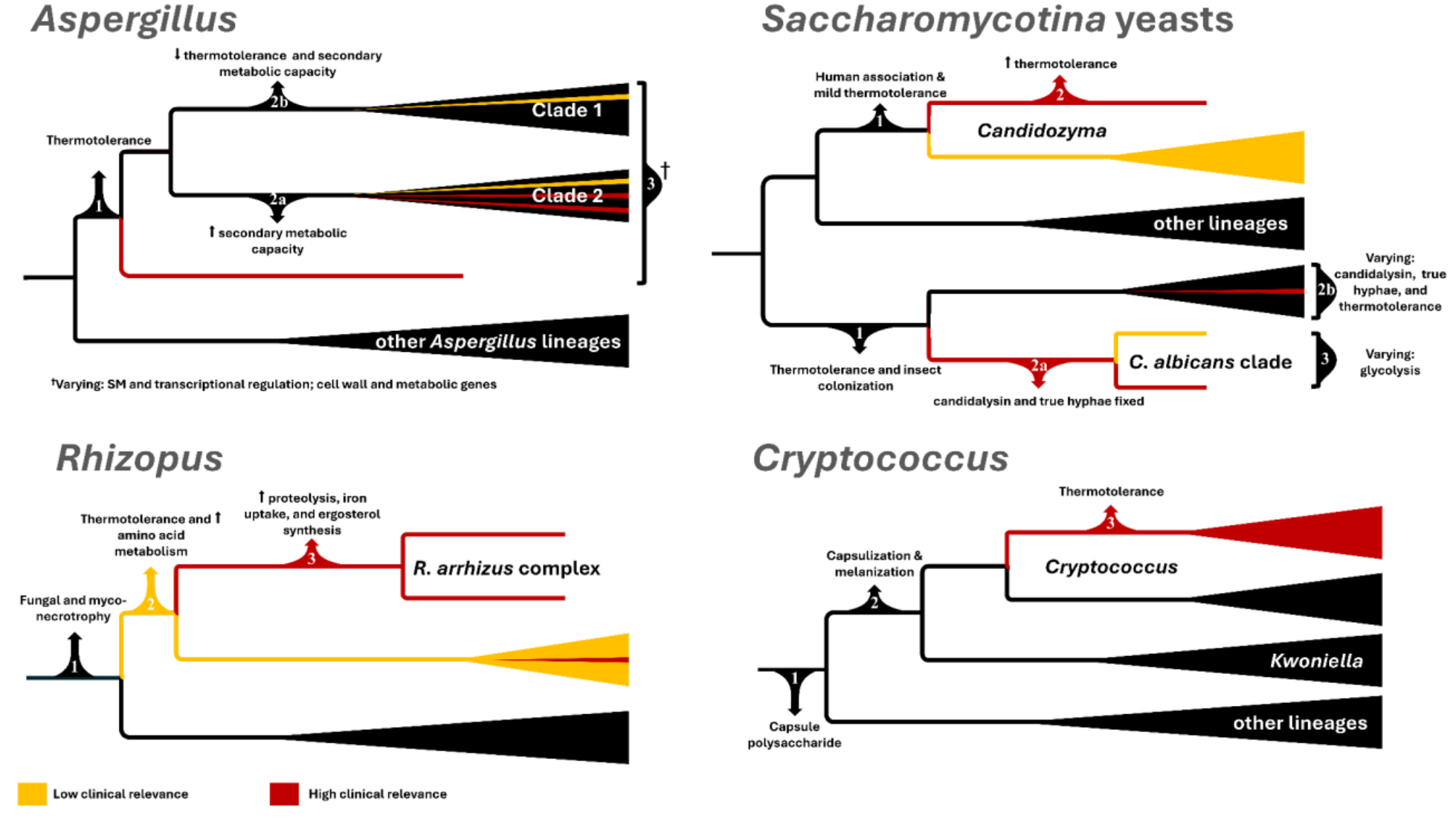
Evolution of fungal pathogenicity is a stepwise process. Many traits that enable pathogenicity evolved prior to the diversification of the pathogens present today. Acquisitions of new infection-relevant traits increase the potential for clinical relevance. Steps are indicated by numbers. Extant species vary in many traits, resulting in variable clinical relevance, as exemplified in the *Aspergillus* and *Saccharomycotina* lineages, indicated by brackets. Similarly, loss of certain traits in a clade can lead to reduced incidence of CR as seen in the 2b steps in both the *Aspergillus* and *Saccharomycotina* panels. Note that both trait and lineage evolutionary histories have been simplified for easier visualization and depiction of the stepwise emergence of pathogenicity in different fungal lineages. The *Saccharomycotina* yeasts are simplified to show two, distantly related, acquisitions of pathogenicity, as examples of the numerous acquisitions in the clade. Data for this figure can be found in: *Aspergillus*: this study, *Saccharomycotina*^84–89^, *Cryptococcus*^90,91,91^, and *Rhizopus*^92,93^.

Clades where pathogenicity has evolved repeatedly offer more opportunities for understanding the steps involved. The common ancestor of *Sporothrix*, which contains an environmental clade of mostly saprophytic and coprophytic species and a clinical clade, was likely mildly thermotolerant^96,97^. Interestingly, the clinical clade experienced a further increase of thermotolerance^97^, which is similar to the increase in thermotolerance that we observed in the *Aspergillus* CR-dense clade 2 (Supplementary figure 2). A similar stepwise evolution of pathogenicity is observed in the pathogenic *Saccharomycotina* yeasts^98^, where each of the pathogens *Candidozyma auris*^84^, *Candida albicans*^99^, *Nakaseomyces glabratus*^99,100^, and *Pichia kudriavzevii*^101^ independently evolved thermotolerance. *Candida albicans* and its close relatives gained thermotolerance at the same time as they evolved the ability to produce true hyphae^85^ and candidalysin, a peptide toxin necessary for pathogenicity^102^, which resembles the concurrent increase of thermotolerance and SM biosynthesis we see in the CR-dense clade 2 (Figure 10). Extant *Candida* species vary greatly in these traits and in their pathogenicity, which is also very similar to what we observe within section *Fumigati*. Insect colonization may have preceded the *C. albicans* clade’s thermotolerance, as most of the closest related species are found in the digestive tracts of insects^88^. Similarly, the gain of thermotolerance in *C. auris* was likely preceded by adaptations important for human colonization; multiple species closely related to *C. auris* have limited thermotolerance but can cause skin rashes, suggesting certain traits necessary for colonization evolved before thermotolerance^84^. In *Nakaseomyces*, thermotolerance preceded the evolution of *N. glabratus* and the expansion of epithelial adhesin genes linked with its pathogenicity^103^.

The natural environments occupied by *Aspergillus* fungi may have contributed to the accidental evolution of key infection-relevant traits, and perhaps to the evolution of their pathogenicity. For example, animal decomposition can reach temperatures of ∼50°C^104^ and several pathogenic *Aspergillus* species are found as natural carcass saprophytes^105^. Similarly, certain *Saccharomycotina* yeast species, such as *P. kudriavzevii*, associate with cacti and are ecologically successful in harsh desert climates^101^. Species from different lineages of cactophilic yeasts can cause rare opportunistic fungal infections, raising the hypothesis that cactophily might be a “launching pad” for pathogen emergence^101^. In *Rhizopus*, fungal necrotrophy and occasional insect pathogenicity are observed in the lineages most closely related to the thermotolerant human *Rhizopus* pathogens^106^. Degradation of fungal and insect tissues require adaptations that could aid survival within mammalian tissues. Pathogenic *Rhizopus* species also have a higher capacity to utilize amino acids compared to species intolerant to human body temperatures (e.g. *Syzygites megalocarpus*, *Sporodiniella umbellata*, and *Rhizopus stolonifer*), possibly underlying a shift in their nutrient preferences towards protein rich sources^106^.

From a genomic perspective, expansions of metabolic genes or metabolic capacity are emerging as an important step in the evolution of pathogenicity. For example, the large difference in pathogenicity between *C. albicans* and *Candida dubliniensis* appears to be due to increased expression of glycolysis genes^89^. Similarly, a whole genome duplication prior to the diversification of *Rhizopus delemar* and *Rhizopus arrhizus*, two of the most common causes of mucormycosis, vastly expanded their proteolytic, ergosterol synthetic, and iron uptake capacities^93,107^. We also find that genes involved in iron homeostasis, lipid, and amino acid metabolism vary in their presence between the two major section *Fumigati* clades (Supplementary figure 6). Similarly, independent increases in the relative ratio of protein-to-carbohydrate metabolic genes are associated with the evolution of pathogenicity in the *Ajellomycetaceae* and *Onygenaceae* (order *Onygenales*), a fungal clade with prevalent pathogens, such as *Histoplasma, Coccidioides,* and *Paracoccidioides*^29^. These metabolic preference shifts appear to coincide with gains of thermotolerance, and in *Onygenaceae*, an increased capacity of zinc metabolism, likely contributing to the repeated evolution of CR in the pathogenic clades^108,109^.

From our findings in section *Fumigati* and the above examples (Figure 10), a model emerges where the evolution of pathogenicity takes place in a stepwise manner. The first step typically involves the accidental (in the context of pathogenicity) acquisition of key functional traits, such as thermotolerance, metabolic rewiring, or the ability to produce SMs that affect host biology. Acquisition of such traits enables colonization and growth within hosts, heightening the probability of CR. Given that such functional traits are often associated with adaptation to novel ecological niches, these traits are often ancient and present across entire fungal clades. Subsequent acquisition of additional traits in specific species or subclades within these lineages occasionally results in trait combinations that modulate the probability of CR. Under this model, the species-specific differences that we observe in our selection results (Figure 9) may very well be associated with these additional traits that tip species toward CR. One implication of our model is that, within species, we should expect to see conservation of some pathogenicity-associated traits and variation in others. For example, thermotolerance, a trait that is widely conserved across section *Fumigati*, tends to also be highly conserved within species (e.g., across strains of *A. fumigatus* and *A. fischeri*)^110^; similarly, in *C. albicans*, phospholipase and proteinase production is highly conserved^111^ as is urease production in *C. neoformans*^112,113^. In contrast, there is extensive population variation for other infection-relevant traits in many pathogenic species, such as: both *A. fumigatus* and *A. fischeri* survival in macrophage co-culture^110^, immune masking within several pathogenic *Saccharomycotina* yeast species^114^, melanization within *Cryptococcus neoformans*^115^, and thermotolerance within *Coccidioides immitis*^116,117^. That infection-releavant traits are highly conserved in some clades but vary both between and within species in others (e.g., thermotolerance) suggests that there are multiple paths to pathogenicity^118^, and neither the steps nor their order are fixed. Thus, understanding the potential clinical relevance of fungal lineages will likely require characterization of the functional traits and ecological niches of each of its member species at both the intraspecific and interspecific levels.

## Acknowledgments

We thank members of the Rokas lab for helpful discussions and feedback. Computational infrastructure at Vanderbilt University was provided by The Advanced Computing Center for Research and Education (ACCRE). This research was supported by the National Institutes of Health National Institute of Allergy and Infectious Diseases (R01 AI153356). O.L.R. was supported by the National Science Foundation Graduate Research Fellowship Program under Grant No. 2444112. Research in A.R.’s lab is also supported by the National Science Foundation (DEB-2110404) and Vanderbilt University. We thank the Fundação de Amparo à Pesquisa do Estado de São Paulo (FAPESP) grants numbers 2021/04977-5 (GHG); Conselho Nacional de Desenvolvimento Científico e Tecnológico (CNPq) grant numbers 303006/2024-2 and 405934/2022-0 (The National Institute of Science and Technology INCT Funvir, and Fundação Coordenação de Aperfeiçoamento do Pessoal do Ensino Superior, CAPES), from Brazil (GHG). This work was also funded by the Joint Canada-Israel Health Research Program, jointly supported by the Azrieli Foundation, Canada’s International Development Research Center, Canadian Institutes of Health Research, and the Israel Science Foundation (GHG). The funders had no role in study design, data collection, and analysis, decision to publish, or preparation of the manuscript.

## Contributions

T.J.C.S., D.C.R., O.L.R., A.L.C., N.H.O., G.H.G., and A.R. conceived and designed the study. Experimental work was carried out by A.G., P.R., M.R-G., H.A.R., Z.R., T.F.dR., C.F.P., and J.H.; T.J.C.S., D.C.R., O.L.R., A.L.C., T.N.G., and T.D. analyzed and interpreted the results. T.J.C.S. and A.R. wrote the manuscript; all authors provided comments.

## Methods

### Species and strain growth conditions & conidia isolation

All species and strains are detailed in supplementary table 2. Unless otherwise specified, species were grown at 37°C. Asexual spores or conidia of each species were grown on minimal medium (1% [wt/vol] glucose, nitrate salts, trace elements, pH 6.5, 2% agar) from glycerol stocks (stored at -80°C). Trace elements and nitrate salt composition were as described previously^1^. Unless otherwise specified, conidial suspensions were obtained by harvesting 3-day-old cultures grown at 37°C on minimal media using phosphate-buffered saline (PBS)filtered through a Miracloth (Calbiochem). Conidial suspensions were spun for 5 minutes at 3000 x g, washed with PBS three times, counted with a hemocytometer, and resuspended at a desired concentration.

### Phenotyping

#### Bone-marrow derived macrophage culture and cytokine analysis

Starting cultures for each species were grown on minimal medium agar plates at 37 °C for 3 days. Conidia were harvested in sterile water with 0.05% (vol/vol) Tween80. The resulting suspension was filtered through two layers of gauze (Miracloth, Calbiochem). The conidial concentration was determined using a hemocytometer.

BALB/c bone marrow-derived macrophages (BMDMs) were obtained as previously described^119^. Briefly, bone marrow cells were cultured for 7–9 days in DMEM GlutaMAX^tm^ (Gibco, Thermo Fisher Scientific Inc.), supplemented with 10% (vol/vol) FBS and 20% (vol/vol) L-Cell Conditioned Media (LCCM) as a source of macrophage colony-stimulating factor (M-CSF) on non-treated Petri dishes (Optilux - Costar, Corning Inc. Corning, NY). Twenty-four hours before experiments, BMDM monolayers were detached using cold PBS (Hyclone, GE Healthcare Inc. South Logan, UT) and seeded at a density of 1 x 10^6^ cells per well in 24-well plates (Greiner Bio-One, Kremsmünster, Austria), containing 1 mL of culture medium per well. Cells were cultured in DMEM GlutaMAX^tm^ (Gibco, Thermo Fisher Scientific Inc.) supplemented with 10% (vol/vol) FBS, 10 U/mL penicillin, and 10 mg/mL streptomycin, 2 mM L-glutamine, 25 mM HEPES (pH 7.2) (Gibco, Thermo Fisher Scientific Inc.) at 37 °C in 5% (vol/vol) CO_2_ for the indicated periods.

After 24 h of adhesion, cells were challenged with conidia from each fungal species at a multiplicity of infection (MOI) of 1:10 and co-cultured at 37 °C with 5% (vol/vol) CO_2_ for 24 h. BMDMs were also stimulated with lipopolysaccharide (LPS; standard LPS, E. coli o111: B4; Sigma-Aldrich, 500 ng/mL) plus Nigericin (tlrl-nig, InvivoGen 5 μM/mL) as a positive control. Cells cultured in cell medium alone, which served as a negative control. Cell culture supernatants were collected and stored at −20 °C until cytokine levels (TNF-α, IL-6, and IL-10) were assayed using Mouse DuoSet ELISA kits (R&D Systems, Minneapolis, MN, USA, according to the manufacturer’s instructions). Absorbance was measured at 450 nm using a microplate reader (Synergy™ HTX Multi-Mode, BioTek).

#### Macrophage killing assay

BMDMs were seeded at a density of 1 x 10^6^ cells/mL in 24-well plates (Corning® Costar®) and challenged with conidia at an MOI of 1:10. Cells were incubated at 37 °C with 5% (vol/vol) CO_2_ for 24 h. After incubation, culture medium was removed and cells were washed thrice with ice-cold PBS. Subsequently, 2 mL of ice-cold sterile water was added to each well. A P1000 tip was then used to scrape the cell monolayers, and the resulting cell suspensions were collected. The suspensions were diluted 1:1000, and 100 μl from each was plated on Sabouraud agar. The plates were incubated at 37 °C overnight, and the colonies were counted. To verify the initial inoculum availability, a fresh conidial suspension was adjusted to 1 x 10^3^ cells/mL, and 50 μL of this dilution was plated on Sabouraud agar to determine the initial CFU count. The percent survival relative to the initial inoculum was calculated for each species by first determining the CFU/mL recovered from the plates and then normalizing this value to the initial conidial density of 1 x 10^7^ cells/mL. All assays were performed with at least six replicates in at least two independent experiments.

#### Thermotolerance assay

Thermotolerance radial growth assays were performed using conidia initially grown on solid minimal media at 37°C for three days. 2 mm plugs were excised from each plate in triplicate before being placed in the center of fresh solid minimal media cultures. These cultures grew at 30°C, 37°C, 40°C, and 45°C. After four days of growth, the culture radius was highlighted using a thin tipped marker under a dissecting scope (Leica S6D), and plates were digitally scanned using an Epson Perfection V39 II bed scanner. Plate images were then measured using the ImageJ (version 1.54i) measuring tool. Pixel size was scaled using a ruler scanned with every image. Three technical replicates were included in each of three biological replicates performed for every species. Marker species, species with well-characterized growth in the lab, *A. fumigatus* (CEA10) and *A. fischeri* (NRRL181), were included in every biological replicate as a control for batch effects. Cytokine concentrations were interpolated from a standard curve and statistical associations were determined using phylogenetic logistic regression.

#### Thermal maximum curve fitting

Growth data for each species were used for modeling growth curves to calculate thermal maximum (T_max_), or the temperature where growth ceases. The Breire-2^120^, universal temperature performance curve^121^, and a quadratic model were all initially used to estimate T_max_. The minimum temperature for each model used was 4°C and 0.61 cm^2^ was subtracted from growth measurements to remove the initial growth conditions from the calculation. After fitting each model with these parameters, the quadratic model was the best fit across all species, based on the Akaike Information Criterion (AIC). Additionally, the other two models were consistently too conservative in their estimates (compared to known growth curves for *A. fumigatus*), because they heavily penalized growth past the optimum.

#### Ancestral state reconstruction of growth at 37°C

To compare evolutionary patterns of growth at 37°C across section *Fumigati*, we used mean radial growth measurements at 37°C. Phylogenetic analyses were conducted in R (v4.3.2). Phylogenetic signal was evaluated using Blomberg’s K^110^ with 9,999 randomizations and Pagel’s λ^111^ using the phylosig() function, and ancestral mean growth was inferred under Brownian motion^112^ using fastAnc() function. Both functions are from the phytools package (v2.4.4).

#### Phenotypic phylogenetic signal

Phylogenetic signal was calculated for each trait in R (v4.5.0) using the package phylobase (v0.8.12). Mean values for each species and each measured trait were square-root transformed and then used in combination with the BUSCO phylogeny, with *A. clavatus* trimmed, to make a phylo4d object using phylo4d(). Then the phyloSignal() function was used to generate the statistics for each trait. Flextable (v0.10.0) and webshot (v0.1.2) were used to make the visualization.

#### Trait imputation

Prior to clustering the phenotypic data, an IL-10 measurement was imputed for *Aspergillus fischeri*, as its value was not measured for this species. Data were imputed in R using Rphylogars (v0.3.10). Using the BUSCO tree and data from every other species, we tested a Brownian Motion and Early Burst model using phyloPars. Brownian motion was a statistically better fit based on AIC. Using this model, IL-10 values were calculated using a leave-one-out framework, dropping one species and recalculating the IL-10 value. The mean of the imputed values was then used for clustering.

#### Trait clustering

Traits were clustered using the R stats package (v4.5.0) function prcomp() with both center and scale arguments TRUE. Mean values for each trait were calculated prior to clustering. ggbiplot (v0.6.2) and ggrepel (v0.9.8) were used for plotting.

#### Mouse husbandry

For the murine model, female BALB/c mice (6–8 weeks old; 20–22 g body weight) were obtained from the Institutional Animal Facility of the Ribeirão Preto Medical School, University of São Paulo. After transfer, animals were housed in the animal facility of the Faculty of Pharmaceutical Sciences of Ribeirão Preto, University of São Paulo, under standard hygienic conditions. Animal experiments were performed in accordance with institutional and national ethical guidelines and were approved by the Animal Ethics Committee of the University of São Paulo, Ribeirão Preto campus (protocol no. 23.1.547.60.8). All efforts were made to minimize animal suffering throughout the experimental procedures. Animals were housed in individually ventilated cages under controlled environmental conditions, including a 12 h light/12 h dark cycle, 40%–60% relative humidity, and ambient temperature of 22°C. Animals had continuous access to food and water ad libitum throughout the study.

#### Ethics statement

All animal experiments were performed in accordance with institutional and national ethical guidelines and were approved by the Local Animal Ethics Committee of the University of São Paulo, Ribeirão Preto campus (protocol no. 23.1.547.60.8; *“Characterization of virulence and immunopathogenicity of Aspergillus spp. in a murine model”*). All procedures complied with Brazilian regulations for animal experimentation, and all efforts were made to minimize animal suffering.

### Chemistry

#### Growth and Extraction of cultures for chemical analysis and identification of secondary metabolites

Fungal species (n=31) were grown in oatmeal cereal media (Quaker old fashioned breakfast oats) for characterization of secondary metabolite profiles^31^. Briefly, mycelia were harvested from fungi grown on malt extract agar (MEA, Difco) Petri dishes and then transferred to sterile Falcon tubes with 10 mL YESD media (YESD; 20 g soy peptone, 20 g dextrose, 5 g yeast extract, 1 L deionized H_2_O). These cultures were grown for 7 days on an orbital shaker (∼100 rpm) at room temperature (∼23 °C) and used to inoculate the oatmeal cereal media, which was prepared by combining 10 g of oatmeal in a 250 mL, wide-mouth Erlenmeyer flask with ∼17 mL of deionized water followed by autoclaving at 121 °C for 30 min. For each species, three flasks of each of the samples (i.e., three biological replicates per species per temperature) were incubated for 10 d at either 30 °C or 37 °C. Since it is known that light modulates growth, sexual reproduction, and secondary metabolite production in fungi^122^, the incubators were equipped with LED lamps (Ustellar, flexible LED strip lights; 24 W) with light regulated into 12:12 h dark/light cycles^123^.

At the end of 10 d, each individual flask was extracted by adding 60 mL of CHCl_3_-MeOH (1:1), chopping with a spatula, and shaken overnight (∼16 h) at ∼100 rpm at room temperature. The cultures were then filtered *in vacuo*, and 90 mL of CHCl_3_ and 150 mL of deionized water were added to each filtrate. The mixture was then transferred to a separatory funnel and shaken vigorously. The organic layer *(i.e*., bottom layer) was drawn off and evaporated to dryness *in vacuo*. The dried organic layer was reconstituted in 100 mL of CH_3_CN-MeOH (1:1) and 100 mL of hexanes, transferred to a separatory funnel, and shaken vigorously. The defatted organic layers (*i.e.* the bottom layer) were evaporated to dryness.

All the defatted organic layers were analyzed individually by UPLC-HRESI-MS utilizing a Thermo LTQ Orbitrap XL linear ion trap mass spectrometer equipped with a heated electrospray ionization source coupled with a Waters Acquity UPLC which utilized a BEH C18 column (1.7 μm; 50 × 2.1 mm) set to 40 °C and a flow rate of 0.3 mL/min. The mobile phase consisted of a linear gradient of CH_3_CN − H_2_O (both acidified with 0.1% formic acid), starting at 15% CH_3_CN and increasing linearly to 100% CH_3_CN over 8 min, with a 1.5 min hold before returning to the starting conditions. *A udagawae* was excluded from analysis due to poor growth. Data for *A. fumigatus*^110^, *A. fischeri*^25^, and *A. oerlinghausenensis*^124^ were taken from previous studies and reanalyzed.

Mass spectral data were processed using MzMine to generate chemical feature lists and extracted fragmentation data. These chemical feature lists were analyzed using an in-house program to detect chromatographic features that correspond to SMs from an in-house library of over 700 fungal SMs^125,126^. To be selected, a feature had to match the following three criteria: the feature has to have a peak area above 1 x 10^6^, the feature has to have an exact mass within 5 ppm of the calculated exact mass for one of the SMs in the library, and the feature has to have an elution time within 0.25 minutes of the SM for which its exact mass matched. This list of features is referred to as the SM detections. Then, this list of SM detections was further reduced by eliminating any SM that did not occur in at least two of the three biological replicates for the same temperature of at least one fungal species.

To further increase the confidence that a detected SM is present in the extracts, the SM detections for each of the remaining 170 SMs was evaluated and annotated for peak quality and fragmentation matching. A total of 71 SMs were eliminated for not having fragmentation data and peaks that were little more than noise detection. The resulting list of 99 SMs was designated as the 50% confidence threshold. A 70% confidence threshold was created by removing SMs that failed one or more of the following criteria. Small peaks, no fragmentation data, few fragmentation matches, or fragmentation data that did not match the reference standard. A 90% confidence threshold was created by removing SMs that failed for one of the following reasons. Had a single sharp peak, but either had only 1 fragmentation match, or no reference fragmentation data to compare against. SMs that make it past this threshold have a high degree of confidence that the SM is present in the sample The resulting list of 62 SMs was designated as the 90% confidence threshold.

Secondary metabolite (SM) identification was evaluated at 50%, 70%, and 90% confidence thresholds. We selected the 70% threshold as a balance between annotation confidence and SM retention, which retained 67 compounds and 537 positive species-SM pairs, compared with 95 SMs at 50% and 59 SMs at 90%. Thirty-four species in section *Fumigati* were represented by three biological replicates grown at 30°C and 37°C. *Aspergillus udagawae* was not included due to poor growth, as noted above.

#### Chemiinformatics

Counted Morgan fingerprints were generated for each compound using the RDKit cheminformatics toolkit (RDKit: Open-source cheminformatics. https://www.rdkit.org). Each molecule was loaded using the `Chem.MolFromMolFile()` function, and a count-based Morgan fingerprint (count vector) was computed using the GetMorganGenerator method with a radius of 2 and a fingerprint length of 2048 bits. The `GetCountFingerprint()` function generated the fingerprint as a vector of integer counts for each bit position, rather than a binary presence/absence vector. All fingerprint generation was performed in Python (v3.11). Species’ chemical fingerprints were made by summing the detected Morgan fingerprints across all positions.

Chemical distances between compounds were calculated as the Hellinger distance (which is robust to zero-inflated data) between any pair of aligned Morgan fingerprints. Specifically, for fingerprints `p` and `q` of length `K` the Hellinger distance (`H`) would be:

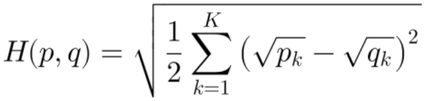

Compounds were then clustered by UPGMA based on the pairwise Hellinger distance matrix: `hclust(pairwise_dist_matrix, method=“average”)`(Figure 4A).

To encode a species-level chemical profile (Figure 4B), individual counted Morgan fingerprints were summed across compounds within each species, and the resulting aggregate vectors were normalized to probability vectors before calculating Hellinger distances. Hellinger distances between the resulting species-level aggregate fingerprints were then calculated and visualized using classical multidimensional scaling (MDS).

Aggregate chemical fingerprints were also generated for each species under each temperature condition. For each species, the temperature-dependent shift in chemical space was quantified as the Hellinger distance between the two aggregate fingerprint vectors representing the two temperature conditions (Figure 4C).

#### Phenotypic trajectory analysis

Homogeneity of dispersion was determined using a Hellinger distance matrix of all species at both temperatures. betadisper() from the package vegan (v2.7-5, [https://vegandevs.github.io/vegan/]) was used to compute dispersion metrics. Then, permutest() was used to determine significance, run with 10,000 permutations. This was performed using only the clinical variance phenotype and clinical variance with temperature; in both instances, the null hypothesis was not rejected indicating the groupings had statistically similar variability.

### Genomics

#### Genome sequencing

Each species was grown at 30°C prior to DNA extraction. High molecular weight genomic DNA was isolated from fungal tissue for long-read sequencing using Zymo GenomicsDNA kit (catalog number D4300) and sequenced on Gridion Oxford Nanopore Technologies using the barcoding native kit library preparation from SeqCoast (Pittsburgh,PA,USA). DNA for short-read DNA sequencing was isolated with Zymo Quick DNA fungal mini prep kit (D6105), followed by Twist Bioscience library kit (San Francisco,USA, SKU 128388) construction before sequencing on NovaSeq 6000 using 2 × 150 bp paired-end sequencing, targeting an average of 30X per sample using Vantage Genomics Core at Vanderbilt (Nashville, TN,USA).

#### RNA sample preparation and isolation

RNA was prepared from 6-day-old conidial suspensions harvested from Malt Extract Agar media for each species with the exception of *A. kwung-chungiae*. Conidia were quantified using a hemocytometer before being adjusted to 1 × 10^8^ conidia/mL. Conidia were then cultured in 250 mL flasks containing 30 mL minimal medium incubated at 30 °C for 24 h, shaking at 250 RPM.

RNA was extracted by pelleting fungal cultures by centrifugation at 9000 rpm, followed by filtration, washing with water, and flash-freezing using liquid nitrogen before storage at −80 °C. Mycelial mass (around 100 mg of tissue) was then homogenized by grinding in liquid nitrogen. Then, RNA was isolated using TRIzol (Invitrogen, cat#15596026) and cleaned up with the RNeasy clean-up method (Qiagen, Catalog Number 74104). Finally, the RNA extract was treated with DNase (Qiagen cat#79254) and was quantified using a spectrophotometer. The purified RNA was stored at −80 °C.

#### RNA sequencing

Total RNA was quantified using a spectrophotometer and assessed using an Agilent Bioanalyzer 2100. RNA integrity was measured before samples were selected for cDNA library preparation using the stranded mRNA (NEBNext Poly (A) mRNA, cat#E3370) library preparation kit and performed with Illumina NovaSeq 6000 S4 paired-end 150 sequencing (Vantage, Vanderbilt).

#### De novo genome assembly

Reads for each species were checked for contamination using Kaiju and assembled using Flye. Long-read assemblies were polished with Illumina reads using pilon. Assemblies were evaluated for completeness using BUSCO^43^ (BUSCO completeness of 94.7-98.6% for the eurotiomycetes_odb10 set of 3,546 genes). Optimization of assembly parameters were determined for each species to maximize BUSCO completeness while minimizing.

#### Genome annotation

Gene models and functional annotations were generated for each species with Funannotate^127^ (v 1.8.17). First, genome assemblies were soft-masked for repetitive elements using RepeatMasker^128^ (v4.2.1) with a combined repeat library consisting of a *de novo* library generated by RepeatModeler2^128^ (v2.0.7) and the Fungi partition of the Dfam database^129^. Funannotate then used RNA-seq data to *de novo* assemble transcripts for training using Trinity^130^. In one case where RNA-seq data were unavailable (*A.kwung-chungiae*), training was performed using the pre-trained *Aspergillus fumigatus* model available in Funannotate. Protein-coding gene models were then predicted within Funannotate with AUGUSTUS^131^ (v 3.5.0) using the trained parameters and transcript/protein evidence, and the resulting models were processed through Funannotate’s Evidence Modeler–based prediction step. Predicted peptides shorter than 50 amino acids and models overlapping transposable elements were removed. Transfer RNA genes were predicted with tRNAscan-SE^132^ (eukaryotic mode). Functional annotation of the final gene models was performed with the Funannotate annotate module, supplemented by supplemental output from InterProScan (v 5.61-93.0) and by eggNOG/eggNOG-mapper annotations.

#### Phylogenetics

To infer the phylogeny for section *Fumigati*, single-copy orthologs were determined from 35 species from the section with one outgroup, *Aspergillus clavatus*, using BUSCO^43^ (v5.4.6) and the eurotiomycetes_odb10 database ( 103 genomes, 3,546 BUSCOs). The nucleotide sequences of single copy BUSCOspresent in at least 95% of species (N=3,195, were aligned using MAFFT^133^(v7.526) and used to build the species phylogeny with IQ-TREE^134^ (v2.3.1). *Aspergillus clavatus* was designated as the outgroup (`-o A.clavatus_NRRL1`) and IQ-Tree’s built in ModelFinder parameter was invoked (`-m MFP`) to deterministically (`--seed 20251`) select the best fit substitution model (GTR+F+I+R10), and IQTree’s UFboot (`-B 1000`) was used to provide an estimation of tree support.

#### Time tree estimation

Using the mean age estimates for *A. clavatus, A. fumigatus, A. thermomutatus, A. udagawae, A. lentulus*, and *A. fischeri* in Steenwyck *et al.* 2019^135^ and the species phylogeny, the ‘makeChronosCalib’ and ‘chronos’ tools from R package phytools v2.4-4^136^ were used to determine the age of each node in the phylogeny.

#### Gene family estimation

Orthofinder v3.0^137^ was run using default parameters, supplied with the BUSCO tree, on 35 genomes to determine the orthogroups present in section *Fumigati*, resulting in 16,089 orthogroups. These orthogroups are divided into 5,539 core and 10,550 accessory genes. An additional 10,696 unassigned, singleton genes were used in some analyses and were annotated as orthogroups for those purposes, resulting in 26,785 gene families.

#### Transposable element analysis

Repetitive elements were identified on a per genome basis using the EarlGrey v6.3.3^138^ TE annotation pipeline. Dfam39 library 16, the library including fungal sequences, was used for this analysis.

#### Genomic Associations

##### Ancestral state reconstruction of clinical relevance

The ancestral state of CR was inferred in R (v4.5.0) using ape^139^ (v5.8-1) and phytools^136^ (v2.4-4) with visualizations made using ggtree^140^ (v3.16.3), scatterpie (v0.2.6), and ggimage (v0.3.5). Transition rates between discrete states (*sensu stricto* CR*, sensu lato* CR, and non-CR) were modeled using the fitMK() function with matrices reflecting the equal rates (ER), symmetric (SYM), and all rates different (ARD) models. Additionally, equal and fitzjohn root node prior distributions were tested for all three models. Models were then compared using AIC, with ER being the best model(ΔAIC 3.6); root node prior distributions were statistically indistinguishable. Marginal ancestral state estimates were determined with ancr() using a combination of both ER models. The outgroup species *A. clavatus* was excluded from the ancestral reconstructions because its divergence from section *Fumigati* was double the calculated transition rate between states in the ER model.

The phylogenetic signal for CR was determined using the geiger^141^ (v2.0.11) package using the function fitDiscrete(). Using the BUSCO tree, an ER model was fit with a Pagel’s λ transformation. This model was compared to a “white-noise” model in which traits are assumed to show no phylogenetic covariance. The λ models (λ = 0.86) was 3.595 AIC units better than the white-noise model.

#### Gene family size association

Gene family size was associated with CR using R brms v2.23.0^142^. Before testing models, gene families were filtered for coefficient of variation > 20 and IQR > 0 to remove low-variation gene families; 10,873 gene families remained for testing. After filtering, gene family sizes were log_2_ transformed to account for diminishing returns as gene family sizes increased. Additionally, the log_2_ transformed gene families were scaled using the base R scale() function to aid in model convergence by keeping all gene families within a similar range of sizes.

To determine the optimal brms model, we randomly sampled a set of 10 genes three separate times to test models. Using the base prior set, normally distributed intercept priors, and exponential priors for the standard deviation were tested and compared using posterior probability shape checks and loo() tests from R bayestestR^143^ (v0.18.1). An exponential(0.5) was the best-fit and best-shaped model using a cumulative(‘logit’) family. The model used ordinal clinical relevance as the dependent variable, a post-processed gene family with sizes per species, and the BUSCO phylogeny as a covariance matrix as the explanatory variables using a general formula: ‘clinical_relevance_ordinal ∼ Gene_family_size + (1 | gr(Species, cov = phylogeny_covariance_matrix))’. The model was run with: chains = 7, iter = 4000, warmup = 2000, control = list(adapt_delta = 0.99, max_treedepth = 15), cores = 7.

After running the model on the 10,873 genes, gene families with 95% highest density intervals (HDI) that did not cross 0 were used for downstream analysis, with HDI calculated using hdi() from bayestestR. Probabilities of direction were also used to group positive and negative associations using p_direction(). Gene families from this analysis were further assessed by leave-one-out stability testing and Residual Randomization in Permutation Procedures^144^. In short, gene families found in the initial test were re-tested using update(), with a single species removed; this was performed for each species on each gene family, resulting in 272 gene families that maintain their results regardless of individual species removal. Additionally, each gene family was re-run with randomized residuals, effectively reshuffling the clinical relevance labels with respect to phylogenetic signal. This randomization was performed 999 times for each gene family, and the resulting two-tailed p-value was based on how rare the initial association was compared to the null expectation generated by the permutations. This resulted in no significant gene families, likely due to insufficient statistical power to distinguish the stable gene family hits from gene family changes that drift across the phylogeny and correlate with clinical relevance.

An additional analysis was performed using a binary framework to test for genes associated with transitions between non-CR and *sensu stricto* CR. The formula for this model was ‘clinical_relevance_ordinal ∼ Gene_family_size + (1 | gr(Species, cov = phylogeny_covariance_matrix))’ using a Bernoulli(‘logi’) model and it had the same parameters as the ordinal test. This resulted in an additional 5 genes for the analysis after stability testing, for a final 277 gene families associated with CR..

#### Scans for shifts in natural selection on protein-coding DNA sequences

##### Multiple sequence alignments and alignment processing

Using the orthogroups identified by OrthoFinder, all protein-coding genes were aligned at the protein level using MAFFT^133^ (v7.526) with the “--auto” command-line parameter option. We then trimmed the resulting alignments using trimAl^145^ (v1.5.rev1) with the “-gappyout” algorithm. We also performed back-translation to codon-level alignments with trimAl.

##### HyPhy RELAX

To test for shifts in the strength of natural selection on protein-coding genes in CR lineages, we employed the RELAX model as implemented in HyPhy^77^ (v2.5.97). As the implementation of RELAX assumes two groups of species, we divided species into CR (foreground) and non-CR (background) species (Supplementary table 2). In this case, the 9 CR species were determined to be *A. fumigatus, A. fischeri, A. udagawae, A. lentulus, A. thermomutatus, A. hiratsukae, A. viridinutans, A. fumigatiaffinis*, and *A. pseudoviridinutans.* We restricted our analysis to genes present as single-copy one-to-one orthologs, requiring each ortholog to be present in at least 30 species including at least 7 CR species, resulting in 5,192 genes used for the analysis. All RELAX analyses were performed using trimmed codon-level alignments with 3 rate classes. We assumed the species tree topology for all orthogroups. We fit models both with and without synonymous rate variation (SRV), assuming 3 rate classes in the former. Specifically, we test if natural selection shifts among CR species relative to the non-CR species, while allowing for different amino acid sites to evolve under different modes of selection (negative: dn/ds (ω) < 1, neutral: ω ≈ 1, and positive: ω > 1). Model comparisons with the small sample size-corrected Akaike Information Criterion (AICc) overwhelmingly favored the models with SRV for most orthogroups (approximately 98% of orthogroups for both the null and alternative model fits; see Supplementary Figure 8). As a result, we elected to present the models with SRV for all orthogroups. Importantly, the k parameter is applied to all sites, regardless of whether the site is experiencing negative selection, neutrality, or positive selection, the mode of selection, such that *ω_i_*_,*CR*_ = *ω_i_*_,,*nonCR*_*^k^* for all amino acid sites assigned to category i. As such, RELAX reports enable us to capture shifts in the strength (but not the mode) of selection (e.g. positive or negative selection), of natural selection on protein-coding sequence evolution. All models were fit assuming the BUSCO species tree topology.

#### BGC identification

To obtain de novo biosynthetic gene cluster (BGC) predictions, we used antiSMASH v8.0.4^66^ with KnownClusterBlast, ClusterBlast, SubClusterBlast, MIBiG cluster comparison, ActiveSiteFinder, RREFinder, Cluster Pfam analysis, Pfam-based Gene Ontology annotation, TIGRFam analysis, and NCBI genomic context links enabled^66^. Additionally, to identify homologs of characterized BGCs, we combined fai^67^ (v1.6.14) and DIAMOND^68^ (v2.1.11.165). Genomes were pre-processed with prepTG using the skip-redundancy option (-sd), and 2,635 reference BGCs from the MIBiG^146^ (v4.0) were queried against the resulting database using fai with default parameters. We also included three historically important *Aspergillus* BGC references that are not included in the current MIBiG release: gliotoxin (BGC0000361), fumitremorgin (BGC0000356) and xanthocillin (BGC0001990). Because very small reference BGCs can be difficult to identify using fai, complementary DIAMOND searches were performed for one-, two- and three-gene MIBiG references. Hits with amino-acid identity ≥70% were mapped to genome coordinates and grouped into local candidate regions. Hits separated by more than 50 kb were treated as distinct loci, and candidate regions were extracted with 10-kb flanking sequences on either side.

fai matches were classified as present when at least 80% of the reference genes were recovered with an average amino-acid identity of at least 80%. Matches were classified as putative when at least 50% of the reference genes were recovered with at least 70% average identity; all other matches were classified as absent. We tested alternative threshold combinations to evaluate the robustness of the selected thresholds. DIAMOND was used for MIBiG references containing one to three genes. A match was classified as present when every reference gene was recovered with at least 80% identity. Putative matches required at least 70% identity and recovery of one gene from one- or two-gene references or two genes from three-gene references. Mean alignments coverage across the recovered reference proteins needed to be at least 50%. Lower-coverage matches were retained as putative only when at least two genes were recovered and the mean alignment coverage was at least 80% of the matching genome proteins.

Fai and DIAMOND matches were combined, and duplicate predictions were removed by comparing their gene content. Predictions were treated as duplicates when they shared at least two genes, and either had a Jaccard similarity of at least 0.85 or contained at least 90% of the smaller gene set, with no more than eight unique genes in either prediction. The best-supported prediction was retained based on its classification, similarity to the reference, gene recovery, and sequence identity. Predictions were linked to antiSMASH regions when they shared at least two genes and at least half of the predicted gene set. Predictions supported only by MIBiG similarity and antiSMASH regions without MIBiG matches were both retained. When multiple MIBiG references matched the same location, the best-supported assignment was selected based on classification and similarity. MIBiG-linked regions were manually compared with their reference BGCs using clinker^147^ (v0.0.31). Unsupported reference assignments were removed, (e.g., DIAMOND assignments with partial or fragmented protein matches, or limited syntenic support); however, rejected regions that overlapped with an antiSMASH region the prediction was retained.

#### BGC counts, composition, and phylogenetic analyses

To compare the variation in the number of BGCs across species, we counted all BGC regions as well as regions that contained multiple MIBiG BGCs. Phylogenetic analyses were conducted in R (v4.3.2) using phytools (v2.4.4) for phylogenetic-signal testing and ancestral state reconstruction. Phylogenetic signal was evaluated using Blomberg’s K^148^ with 9,999 randomizations and Pagel’s λ^149^, using the phylosig() function, and ancestral BGC counts were reconstructed under Brownian motion^150^ using fastAnc().

#### Virulence gene clustering

An amino acid BLAST library was constructed using a previously curated list of 207 virulence-associated genes using Diamondblast^68^ (v2.1.6). This database was reciprocally BLASTed against each protein sequence of the 35 species so that each gene in the virulence-associated list had one association per species. BLAST hits were then grouped by orthogroup. All but four orthogroups were represented by a single homolog in each species examined. The Jaccard distance based on gene presence/absence was then calculated between all combinations of species in Python (v3.9.19) using SciPy^151^ (v1.13) pdist. This distance matrix was used for downstream analysis in R (v4.5.0). The Jaccard distance matrix was hierarchically clustered using hclust() from the stats (v4.5.0) package. Virulence-associated gene clustering entanglement and cophenetic distance to the BUSCO tree was calculated using untangle() from the dendextend^152^ (v1.19.1) package, and normalized quartet distance was calculated using QuartetStatus() from the Quartet (v1.3.0) package. Visualizations were made using a combination of ggtree^140^ (v3.16.3), dendextend, ggbump (v0.1.9999), and pyplot from matplotlib^153^ (v3.8.4).

#### Clinical relevance meta-analysis

Clinical relevance (CR) was determined by quantifying how often a species from section *Fumigati* was reported in a curated list of studies that either collated clinical case reports of severe aspergillosis or reported the results of large hospital studies. The references used primarily sequence-based species determination (e.g. beta-tubulin, calmodulin, or ITS sequencing). 20 studies were selected for use based on these criteria. Species that appeared in ≥ 6 studies were reported as *sensu stricto* CR; species in ≥ 2 but < 6 studies were reported as *sensu lato* CR; species that appeared in <2 studies were reported as non-CR.

#### Biogeographic analyses

We analyzed binary predicted geographic distributions for 13 species in *s*ection *Fumigati* generated by Riedling et al. (2025)^154^. The species were classified as CR (*n* = 7) or non-CR (*n* = 6). All raster processing was performed in R using terra^155^. To describe the geographic patterns in predicted species richness, we summed the binary predicted distributions for CR and non-CR species. We calculated the area-weighted mean species richness across latitudinal and longitudinal bands and displayed them alongside the human footprint^49^ raster generated using QGIS^156^.

To characterize the environments associated with each species, we extracted species-level environmental means for the 88 continuous variables included in the original distribution models. Non-finite values were replaced with the corresponding variable mean, and each variable was standardized to a mean of zero and a standard deviation of one. We then summarized overall environmental variation among species using phylogenetic principal components analysis under a Brownian-motion model of evolution using the ape^139^ and phytools^136^ R packages. We also displayed the same standardized variables in an ecological heatmap. Species and variables were grouped by hierarchical clustering using Euclidean distances and complete linkage.

To characterize variation in predicted range size, we calculated the total predicted range area of each species in square kilometers. Calculations accounted for changes in raster-cell area across latitudes. We defined high human footprint as the upper area-weighted 75^th^ percentile of human-footprint values across valid land cells. For each species, we calculated its total predicted range area, predicted range area in high human-footprint cells, and proportion of predicted range in high human-footprint cells.

Association between human footprint and CR was carried out using both PGLS and Welch’s two-tailed t-test. Results for Welch’s t-test are reported; however both were insignificant. Reported results use a binary framework of CR v.s. Non-CR. We also made these comparisons using the *sensu stricto* CR, *sensu lato* CR, and non-CR categories. Results using the expanded categories were also not significant. Binary results are reported because they have greater statistical power.

#### Statistical associations

Phylogenetic linear regressions were performed in R (v4.5.0) using the caper (v1.0.4) package. In cases where multiple measurements were performed means were calculated per species prior to regression.

#### Gene ontology enrichment

For the virulence-associated genes, gene family size, and selection analyses, Gene Ontology (GO) terms were gathered from the gene annotations per-ortholog. Briefly, annotations for each species were collated in Python (v3.9.19). Genes were grouped by orthogroup determined in OrthoFinder and unique GO terms were assigned to the orthogroup for downstream GO enrichment. GO enrichment was assessed using TopGO^157^ (v2.60.1).

#### Data availability statement

Sequencing data and genome assemblies associated with this project will become available through GenBank upon publication. All other data necessary to replicate this work will be available on FigShare.

