## Supplementary Tables and Figures for "Synthesis of ecological, phenotypic, chemical, and genetic data supports the stepwise evolution of pathogenicity in a fungal lineage containing multiple clinically relevant species"

| Species | Presence | Clinical relevance | References |
| --- | --- | --- | --- |
| *Aspergillus fumigatus** | 17 | *sensu stricto CR* | Khan et. al. (2024) Therapeutic advances in infectious disease, Zhang et. al. (2023) Infection and Drug Resistance, Zhang et al. (2010) Journal of Infection and Public Health, Symoens et al. (2010) Sabouraudia, Fernandez-Pittol et. al. (2022) Revista Iberoamericana de Micologia, Takeda et. al. (2022) Mycoses, Gautier, Norman, & Ranque (2016) Clinical Microbiology and Infection, Yamamuro et. al. (2022) Antimicrobial Agents and Chemotherapy, Escribano et. al. (2013) Antimicrobial Agents and Chemotherapy, Badali et. al. (2022) Journal of clinical microbiology, Balajee et. al. (2009) Journal of clinical microbiology, Alastruey-Izquierdo et. al. (2013) Antimicrobial agents and chemotherapy, Masih et. al. (2016) J Clin Microbiol, Ogawa et. al. (2023) Journal of Infection and Chemotherapy, Imbert et. al. (2019) Medical mycology, Aneke et. al. (2026) Antimicrobial Agents and Chemotherapy, Tio et. al. (2023) The Lancet Regional HealthWestern Pacific |
| *Aspergillus lentulus* | 15 | *sensu stricto CR* | Kimura, M., & Husain, S. (2025) Medical Mycology, Khan et. al. (2024) Therapeutic advances in infectious disease, Zhang et. al. (2023) Infection and Drug Resistance, Zhang et al. (2010) Journal of Infection and Public Health, Symoens et al. (2010) Sabouraudia, Fernandez-Pittol et. al. (2022) Revista Iberoamericana de Micologia, Imbert et. al. (2021) Mycoses, Takeda et. al. (2022) Mycoses, Gautier, Norman, & Ranque (2016) Clinical Microbiology and Infection, Escribano et. al. (2013) Antimicrobial Agents and Chemotherapy, Badali et. al. (2022) Journal of clinical microbiology, Balajee et. al. (2009) Journal of clinical microbiology, Alastruey-Izquierdo et. al. (2013) Antimicrobial agents and chemotherapy, Aneke et. al. (2026) Antimicrobial Agents and Chemotherapy, Tio et. al. (2023) The Lancet Regional HealthWestern Pacific |
| *Aspergillus udagawae* | 8 | *sensu stricto CR* | Kimura, M., & Husain, S. (2025) Medical Mycology, Zhang et al. (2010) Journal of Infection and Public Health, Imbert et. al. (2021) Mycoses, Escribano et. al. (2013) Antimicrobial Agents and Chemotherapy, Badali et. al. (2022) Journal of clinical microbiology, Balajee et. al. (2009) Journal of clinical microbiology, Aneke et. al. (2026) Antimicrobial Agents and Chemotherapy, Talbot et. al. (2018) Medical Mycology |
| *Aspergillus viridinutans* | 7 | *sensu stricto CR* | Kimura, M., & Husain, S. (2025) Medical Mycology, Gautier, Norman, & Ranque (2016) Clinical Microbiology and Infection, Yamamuro et. al. (2022) Antimicrobial Agents and Chemotherapy, Escribano et. al. (2013) Antimicrobial Agents and Chemotherapy, Badali et. al. (2022) Journal of clinical microbiology, Alastruey-Izquierdo et. al. (2013) Antimicrobial agents and chemotherapy, Talbot et. al. (2018) Medical Mycology |
| *Aspergillus thermomutatus* | 6 | *sensu stricto CR* | Kimura, M., & Husain, S. (2025) Medical Mycology, Symoens et al. (2010) Sabouraudia, Badali et. al. (2022) Journal of clinical microbiology, Balajee et. al. (2009) Journal of clinical microbiology, Alastruey-Izquierdo et. al. (2013) Antimicrobial agents and chemotherapy, Aneke et. al. (2026) Antimicrobial Agents and Chemotherapy |
| *Aspergillus fischeri* | 6 | *sensu stricto CR* | Kimura, M., & Husain, S. (2025) Medical Mycology, Imbert et. al. (2021) Mycoses, Gautier, Norman, & Ranque (2016) Clinical Microbiology and Infection, Badali et. al. (2022) Journal of clinical microbiology, Masih et. al. (2016) J Clin Microbiol, Tio et. al. (2023) The Lancet Regional HealthWestern Pacific |
| *Aspergillus fumigatiaffinis* | 3 | *sensu lato CR* | Gautier, Norman, & Ranque (2016) Clinical Microbiology and Infection, Badali et. al. (2022) Journal of clinical microbiology, Alastruey-Izquierdo et. al. (2013) Antimicrobial agents and chemotherapy |
| *Aspergillus hiratsukae* | 3 | *sensu lato CR* | Gautier, Norman, & Ranque (2016) Clinical Microbiology and Infection, Badali et. al. (2022) Journal of clinical microbiology, Aneke et. al. (2026) Antimicrobial Agents and Chemotherapy |
| *Aspergillus pseudoviridinutans* | 3 | *sensu lato CR* | Badali et. al. (2022) Journal of clinical microbiology, Aneke et. al. (2026) Antimicrobial Agents and Chemotherapy, Talbot et. al. (2018) Medical Mycology |
| *Aspergillus novofumigatus* | 2 | *sensu lato CR* | Kimura, M., & Husain, S. (2025) Medical Mycology, Escribano et. al. (2013) Antimicrobial Agents and Chemotherapy |
| *Aspergillus fumisynnematus* | 2 | *sensu lato CR* | Badali et. al. (2022) Journal of clinical microbiology, Aneke et. al. (2026) Antimicrobial Agents and Chemotherapy |
| *Aspergillus pseudofelis* | 2 | *sensu lato CR* | Imbert et. al. (2019) Medical mycology, Talbot et. al. (2018) Medical Mycology |
| *Aspergillus parafelis* | 2 | *sensu lato CR* | Imbert et. al. (2019) Medical mycology, Talbot et. al. (2018) Medical Mycology |
| *Aspergillus laciniosus* | 1 | non-CR | Kimura, M., & Husain, S. (2025) Medical Mycology |
| *Aspergillus aureolus* | 1 | non-CR | Ogawa et. al. (2023) Journal of Infection and Chemotherapy |

**Supplementary table 1: Species grouped by clinical occurrence. ***Aspergillus fumigatus* was excluded from the 3 studies it does not appear in. Those studies aimed to determine the cause of cryptic infections.

| Species | Origin | Source | Isolate ID | Described | Binary CR | CR | Long read | Short read | RNA | Assembly size | Total genes | Orthogroups | Core genes | Accessory genes | Singleton genes | DNA TEs | LINE TEs | LTR TEs | Rolling circle TEs | SINE TEs | Other TEs | Unclassified TEs |
|---|---|---|---|---|---|---|---|---|---|---|---|---|---|---|---|---|---|---|---|---|---|---|
| *Aspergillus auratus* | Brunei, Indonesia | NRRL ARS | NRRL_4378 | yes | | | yes | yes | yes | 28,882,115 | 10,288 | 9,059 | 5,948 | 3,969 | 371 | 1.202 | 1.971 | 2.239 | 0.204 | 0.005 | 0.699 | 1.429 |
| *Aspergillus aureolus* | Jigawa state; Nigeria | NRRL ARS | NRRL.2244 | yes | | | no | yes | yes | 33,658,498 | 11,888 | 10,381 | 6,196 | 5,368 | 324 | 0.506 | 1.510 | 1.460 | 0.000 | 0.000 | 0.561 | 1.095 |
| *Aspergillus australiensis* | Australia | NRRL ARS | NRRL_2392 | yes | | | yes | yes | yes | 30,654,806 | 11,977 | 10,093 | 6,228 | 5,250 | 499 | 1.035 | 0.574 | 0.678 | 0.000 | 0.006 | 0.589 | 0.654 |
| *Aspergillus brevipes* | Australia | NRRL ARS | NRRL_2439 | yes | | | no | yes | yes | 31,000,047 | 9,218 | 8,585 | 5,919 | 3,192 | 107 | 1.506 | 0.501 | 4.218 | 0.000 | 0.003 | 0.610 | 0.854 |
| *Aspergillus coreanus* | | UNCG/Westerdijck | DTO.311.F6 | yes | | | yes | yes | yes | 32,331,354 | 11,307 | 10,105 | 6,116 | 4,987 | 204 | 1.318 | 1.332 | 4.062 | 0.000 | 0.006 | 0.662 | 1.698 |
| *Aspergillus fennelliae* | USA | NRRL ARS | NRRL.5534 | yes | | | yes | yes | yes | 26,329,006 | 9,825 | 8,806 | 5,990 | 3,494 | 341 | 0.041 | 0.000 | 2.490 | 0.000 | 0.005 | 1.001 | 0.816 |
| *Aspergillus fischeri* | | | DTO.11 | yes | CR | *sensu stricto* | PRJNA1129834 | PRJNA1129834 | PRJNA1129834 | 31,472,367 | 11,182 | 10,096 | 6,053 | 4,905 | 224 | 0.778 | 0.117 | 2.255 | 0.000 | 0.000 | 0.563 | 1.628 |
| *Aspergillus fumigatiaffinis* | | UNCG/Westerdijck | DTO.065.F3 | yes | CR | *sensu lato* | yes | yes | yes | 33,208,032 | 11,976 | 10,491 | 6,148 | 5,538 | 290 | 0.582 | 0.015 | 1.682 | 0.000 | 0.003 | 0.590 | 1.435 |
| *Aspergillus fumigatus* | | | CEA10 | yes | CR | *sensu stricto* | PRJNA1129834 | PRJNA1129834 | PRJNA1129834 | 29,322,347 | 10,540 | 9,538 | 5,942 | 4,274 | 324 | 0.604 | 0.000 | 2.593 | 0.000 | 0.000 | 0.642 | 0.485 |
| *Aspergillus fumisynnematus* | | UNCG/Westerdijck | DTO.171.B2 | yes | | *sensu lato* | yes | yes | yes | 31,801,841 | 11,215 | 10,063 | 6,099 | 4,867 | 249 | 0.224 | 0.000 | 3.187 | 0.000 | 0.005 | 0.549 | 1.190 |
| *Aspergillus hiratsukae* | Japan | NRRL ARS | NRRL.20820 | yes | CR | *sensu lato* | yes | yes | yes | 30,197,476 | 11,141 | 9,917 | 6,051 | 4,758 | 332 | 0.042 | 0.125 | 0.031 | 0.000 | 0.006 | 0.618 | 1.073 |
| *Aspergillus kiddae* | Nicaragua | UNCG/Westerdijck | DTO.341.F9 | not described | | | yes | yes | yes | 32,452,789 | 11,675 | 10,440 | 6,131 | 5,309 | 235 | 0.212 | 0.195 | 1.164 | 0.000 | 0.003 | 0.592 | 1.265 |
| *Aspergillus kwung-chungiae* | The Netherlands | UNCG/Westerdijck | DTO.341.G1 | not described | | | yes | yes | no | 31,691,177 | 10,192 | 9,249 | 6,096 | 3,939 | 157 | 0.214 | 0.000 | 1.407 | 0.000 | 0.005 | 0.563 | 0.914 |
| *Aspergillus laciniosus* | | UNCG/Westerdijck | DTO.308.H2 | yes | | | yes | yes | yes | 33,546,721 | 12,220 | 10,367 | 6,232 | 5,664 | 324 | 1.104 | 0.975 | 3.328 | 0.000 | 0.006 | 0.642 | 2.141 |

| | | | | | | | | | | | | | | | | | | | | | |
|---|---|---|---|---|---|---|---|---|---|---|---|---|---|---|---|---|---|---|---|---|---|
| *Aspergillus lentulus* | | UNCG/Westerdijck | DTO.433.A2 | yes | CR | *sensu stricto* | yes | yes | yes | 30,721,582 | 11,081 | 10,105 | 6,077 | 4,826 | 178 | 0.069 | 0.000 | 0.940 | 0.039 | 0.000 | 0.606 | 1.060 |
| *Aspergillus marvanovae* | Czech Republic | NRRL ARS | NRRL.62486 | yes | | | yes | yes | yes | 34,977,672 | 11,176 | 9,957 | 6,055 | 4,796 | 325 | 0.448 | 0.242 | 9.480 | 0.412 | 0.004 | 0.653 | 3.207 |
| *Aspergillus neoglaber* | France | NRRL ARS | NRRL.183 | yes | | | yes | no | yes | 27,405,556 | 10,481 | 9,355 | 6,016 | 4,189 | 276 | 0.058 | 0.000 | 0.000 | 0.000 | 0.000 | 0.587 | 0.257 |
| *Aspergillus novofumigatus* | Equador | UNCG/Westerdijck | DTO.022.B7 | yes | | *sensu lato* | yes | yes | yes | 32,459,261 | 11,332 | 9,997 | 6,174 | 4,882 | 276 | 0.796 | 0.162 | 3.700 | 0.000 | 0.009 | 0.573 | 1.437 |
| *Aspergillus oerlinghausenensis* | Germany | | CBS.139183 | yes | | | yes | PRJNA577646 | yes | 32,759,200 | 10,216 | 9,489 | 5,968 | 4,062 | 186 | 0.122 | 0.000 | 12.770 | 0.532 | 0.003 | 0.657 | 2.397 |
| *Aspergillus parafelis* | Spain | NRRL ARS | NRRL.62900 | yes | | *sensu lato* | yes | yes | yes | 32,440,266 | 11,507 | 10,295 | 6,103 | 5,188 | 216 | 0.483 | 0.030 | 0.792 | 0.000 | 0.000 | 0.563 | 1.224 |
| *Aspergillus pseudofelis* | Spain | NRRL ARS | NRRL.62902 | yes | | *sensu lato* | yes | yes | yes | 31,964,442 | 11,808 | 10,338 | 6,190 | 5,336 | 282 | 0.641 | 0.000 | 0.128 | 0.000 | 0.000 | 0.543 | 0.771 |
| *Aspergillus pseudolentulus* | Netherlands | UNCG/Westerdijck | DTO.158.H7 | not described | | | yes | yes | yes | 31,765,851 | 11,509 | 10,235 | 6,158 | 5,122 | 229 | 0.061 | 0.000 | 1.163 | 0.000 | 0.000 | 0.594 | 0.775 |
| *Aspergillus pseudoviridinutans* | USA | NRRL ARS | NRRL.6106 | yes | CR | *sensu lato* | yes | yes | yes | 32,398,604 | 11,546 | 10,255 | 6,142 | 5,131 | 273 | 0.709 | 0.041 | 1.462 | 0.000 | 0.003 | 0.543 | 1.691 |
| *Aspergillus quadricinctus* | England | NRRL ARS | NRRL.2154 | yes | | | yes | yes | yes | 30,053,472 | 10,559 | 9,480 | 5,994 | 4,238 | 327 | 0.377 | 0.383 | 3.127 | 0.000 | 0.000 | 0.694 | 1.772 |
| *Aspergillus samsonii* | Denmark (imported) | UNCG/Westerdijck | DTO.331.F8 | not described | | | yes | yes | yes | 31,196,582 | 10,976 | 9,971 | 6,107 | 4,662 | 207 | 0.392 | 0.000 | 1.906 | 0.000 | 0.000 | 0.601 | 1.760 |
| *Aspergillus solicola* | Australia | NRRL ARS | NRRL_35723 | yes | | | yes | yes | yes | 31,174,899 | 11,671 | 10,141 | 6,099 | 5,270 | 302 | 1.385 | 0.666 | 0.494 | 0.092 | 0.005 | 0.609 | 0.757 |
| *Aspergillus sp.unknown* | | UNCG/Westerdijck | DTO.139.H7 | not described | | | yes | yes | yes | 33,069,622 | 11,794 | 10,393 | 6,170 | 5,414 | 210 | 0.910 | 0.910 | 3.529 | 0.159 | 0.006 | 0.651 | 1.989 |
| *Aspergillus spathulatus* | Taiwan | NRRL ARS | NRRL.20550 | yes | | | yes | no | yes | 22,081,350 | 8,244 | 7,508 | 5,821 | 2,029 | 394 | 0.155 | 0.000 | 3.325 | 0.000 | 0.006 | 0.880 | 0.730 |
| *Aspergillus spinosus* | | UNCG/Westerdijck | DTO.055.A1 | yes | | | yes | yes | yes | 35,739,125 | 12,150 | 10,452 | 6,222 | 5,677 | 251 | 1.948 | 1.335 | 4.890 | 0.071 | 0.005 | 0.635 | 2.974 |
| *Aspergillus stramenius* | USA | NRRL ARS | NRRL_4652 | yes | | | yes | yes | yes | 26,971,844 | 9,713 | 8,907 | 5,878 | 3,583 | 252 | 0.866 | 0.601 | 2.997 | 0.000 | 0.005 | 0.659 | 0.864 |
| *Aspergillus takakii* | | UNCG/Westerdijck | DTO.331.H2 | yes | | | yes | yes | yes | 34,500,296 | 12,034 | 10,346 | 6,187 | 5,535 | 312 | 1.994 | 1.531 | 4.285 | 0.048 | 0.005 | 0.612 | 1.775 |
| *Aspergillus thermomutatus* | USA | NRRL ARS | NRRL_180 | yes | CR | *sensu stricto* | yes | yes | yes | 32,484,202 | 11,805 | 10,905 | 6,152 | 5,160 | 493 | 1.172 | 0.901 | 3.102 | 0.000 | 0.000 | 0.663 | 0.807 |

| | | | | | | | | | | | | | | | | | | | | | |
|---|---|---|---|---|---|---|---|---|---|---|---|---|---|---|---|---|---|---|---|---|---|
| *Aspergillus udagawae* | Japan | Vit Hubka | CCF.4662 | yes | CR | *sensu stricto* | yes | yes | yes | 33,531,587 | 11,992 | 10,344 | 6,181 | 5,419 | 392 | 0.416 | 0.274 | 0.675 | 0.000 | 0.003 | 0.564 | 1.453 |
| *Aspergillus unilateralis* | Australia | NRRL ARS | NRRL_577 | yes | | | yes | yes | yes | 29,782,785 | 11,099 | 9,703 | 6,101 | 4,603 | 395 | 0.438 | 0.000 | 1.839 | 0.000 | 0.005 | 0.601 | 1.033 |
| *Aspergillus viridinutans* | Australia | NRRL ARS | NRRL_576 | yes | CR | *sensu stricto* | yes | yes | yes | 33,064,208 | 10,946 | 9,907 | 6,038 | 4,662 | 246 | 0.271 | 0.892 | 5.783 | 0.000 | 0.000 | 0.778 | 2.974 |

**Supplementary table 2: Species and strain information.**

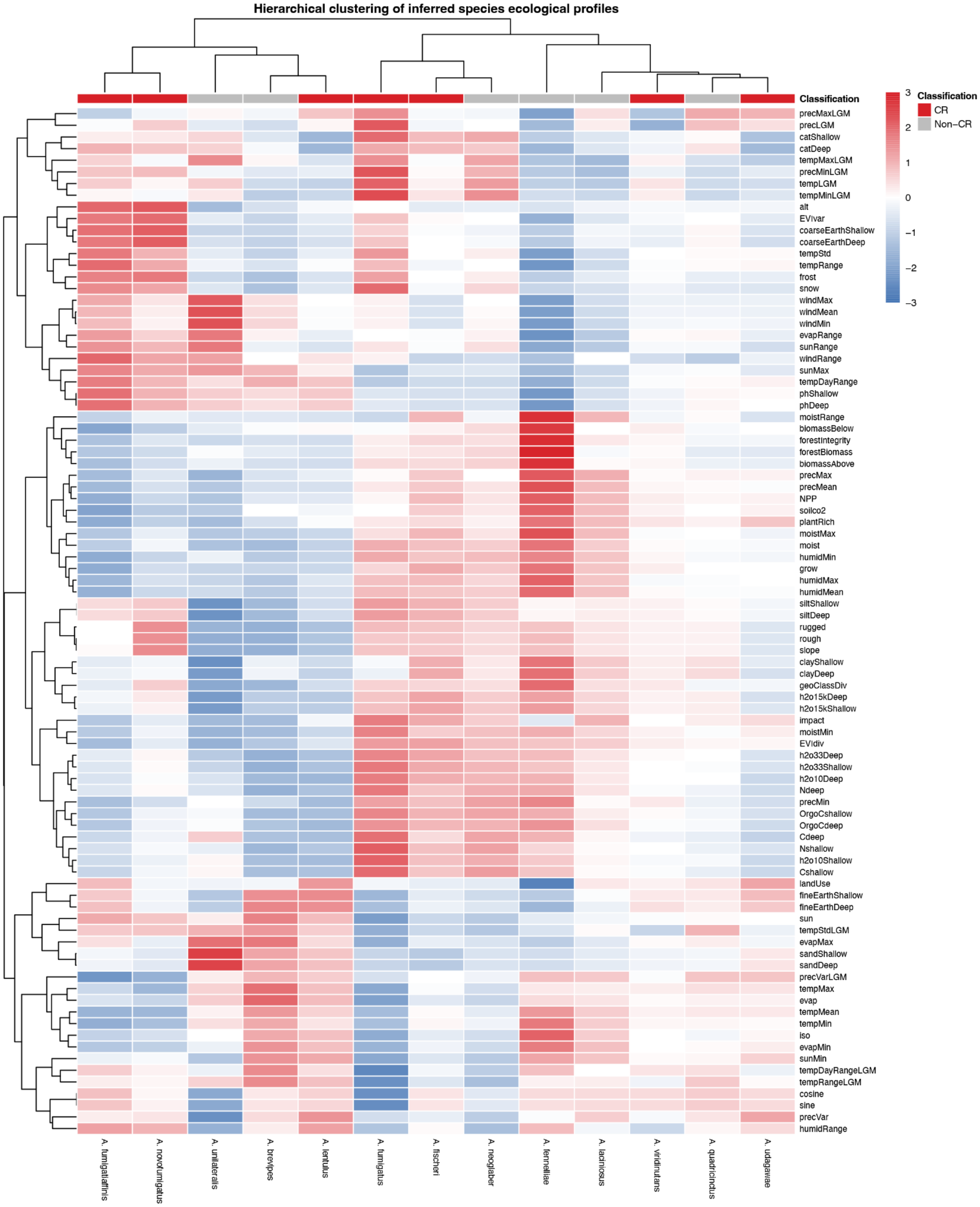


**Supplementary figure 1: Clinical relevance is unrelated to ecological profile.** A heatmap of standardized species-level means for 88 continuous environmental variables extracted from each species’ predicted geographic distributions. Values for each environmental variable were standardized across the species to a mean of zero and a standard deviation of one. Environmental variables are clustered on the left, and species are clustered at the top using Euclidean distances and complete linkage. Colors represent standardized values from -3 (blue, below variable mean) to 3 (red, above variable mean). At the top of the figure, species are colored by their clinical relevance.

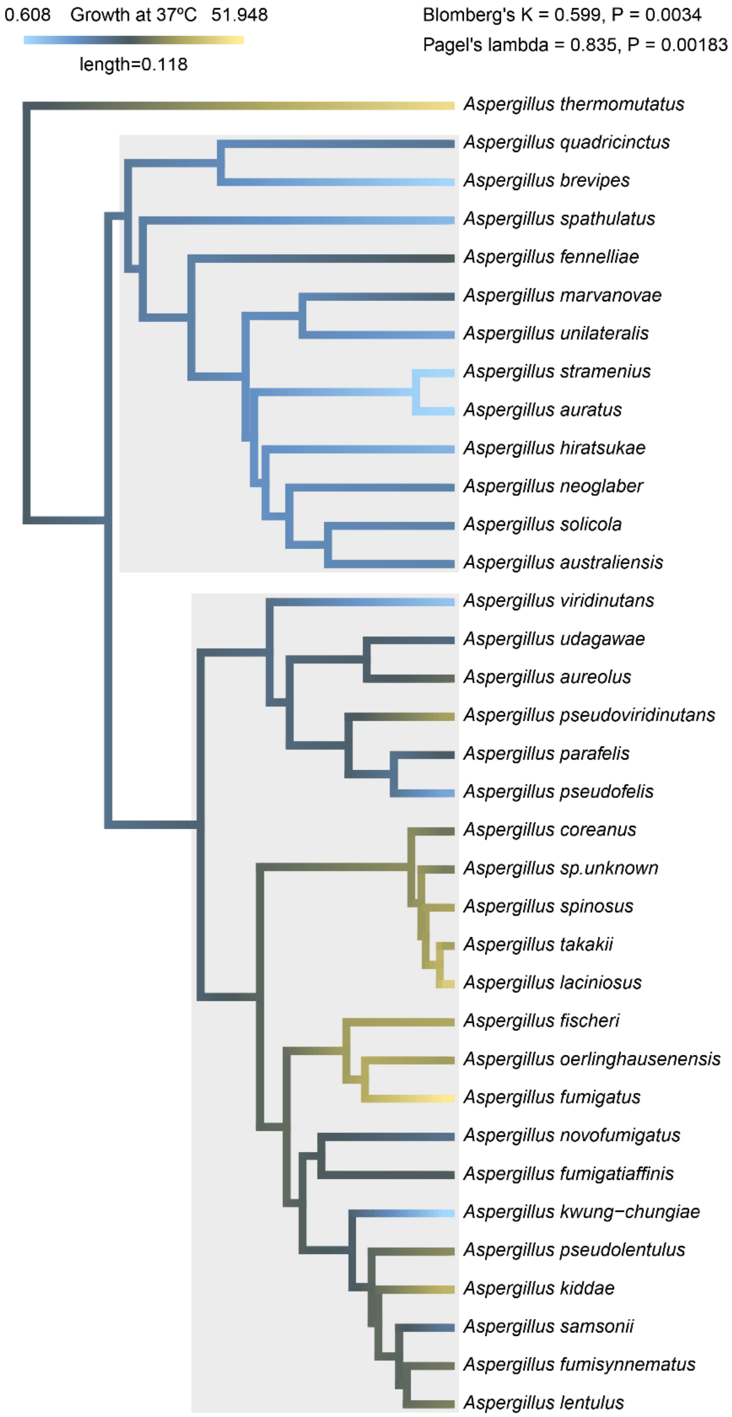


**Supplementary figure 2: Clades 1 and 2 diverge in total growth at human body temperature.** An ancestral reconstruction of section *Fumigati's* mycelial area (in $cm^2$) after growing at 37°C for 96-hours.

Clades 1 and 2 are indicated in grey. Growth size is indicated by color with high in yellow and low in light-blue. Estimates for phylogenetic signal are reported in the top right.

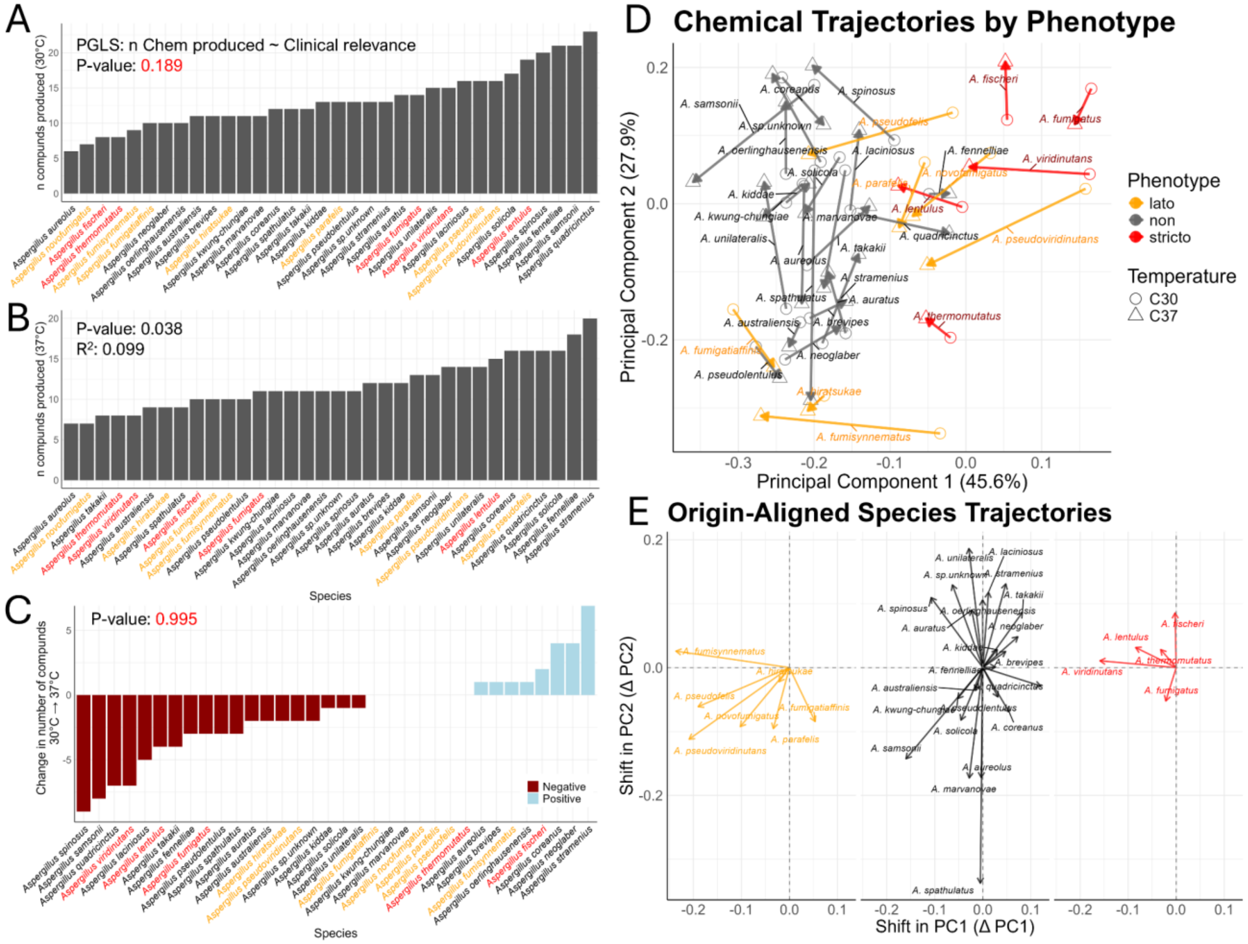


**Supplementary figure 3: Clinically relevant species have comparatively-small secondary-metabolic profiles at human body temperature.** (A, B) Barplot depicting the number of compounds produced at 30°C & 37°C by each species. The x-axis is arranged by the number of compounds, ascending. (C) The net change in total compounds between 30°C & 37°C by species. (D) Principal component plot of the chemical trajectory, the change in chemical fingerprint, between 30°C (circle) and 37°C (triangle). The arrow indicates the direction in space species move between the two conditions. (E) A plot depicting the directional shift seen in D. Species are all arranged at the same starting point and the vector shift of fingerprint is depicted. Species names are colored by CR: *sensu stricto* species are in red, *sensu lato* species are in orange, and non-CR species are in black. Where relevant phylogenetic regression results are depicted.

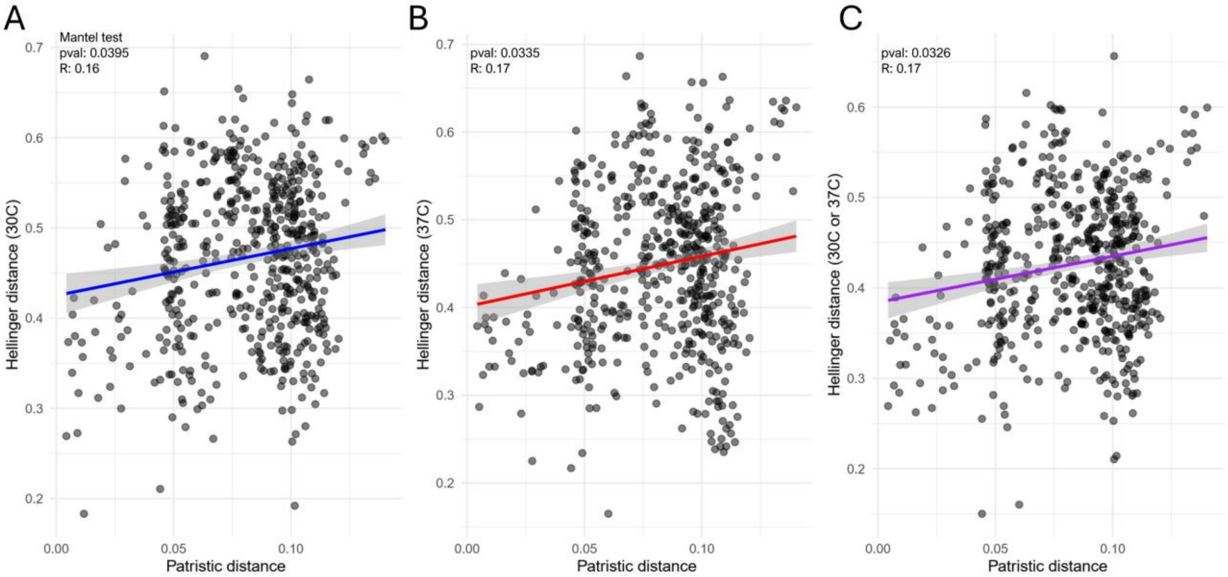


**Supplementary figure 4: Chemical space organization is not strongly constrained by shared evolutionary history.** Relationship between pairwise patristic (phylogenetic) and Hellinger (chemical structural) distances across 34 *Aspergillus* section *Fumigati* species at: (A) 30°C, (B) 37°C, and (C) both temperatures. Each point represents a species pair ($n = 595$ pairs). Lines show the linear regression fit. Mantel tests (Pearson, 9999 permutations) indicate weak, marginally significant correlations between phylogenetic and chemical distance at both temperatures (30°C: $r = 0.160$, $p = 0.04$; 37°C: $r = 0.166$, $p = 0.03$, combined: $r=0.17$, $p = 0.033$), collectively explaining less than 3% of variance in chemical dissimilarity.

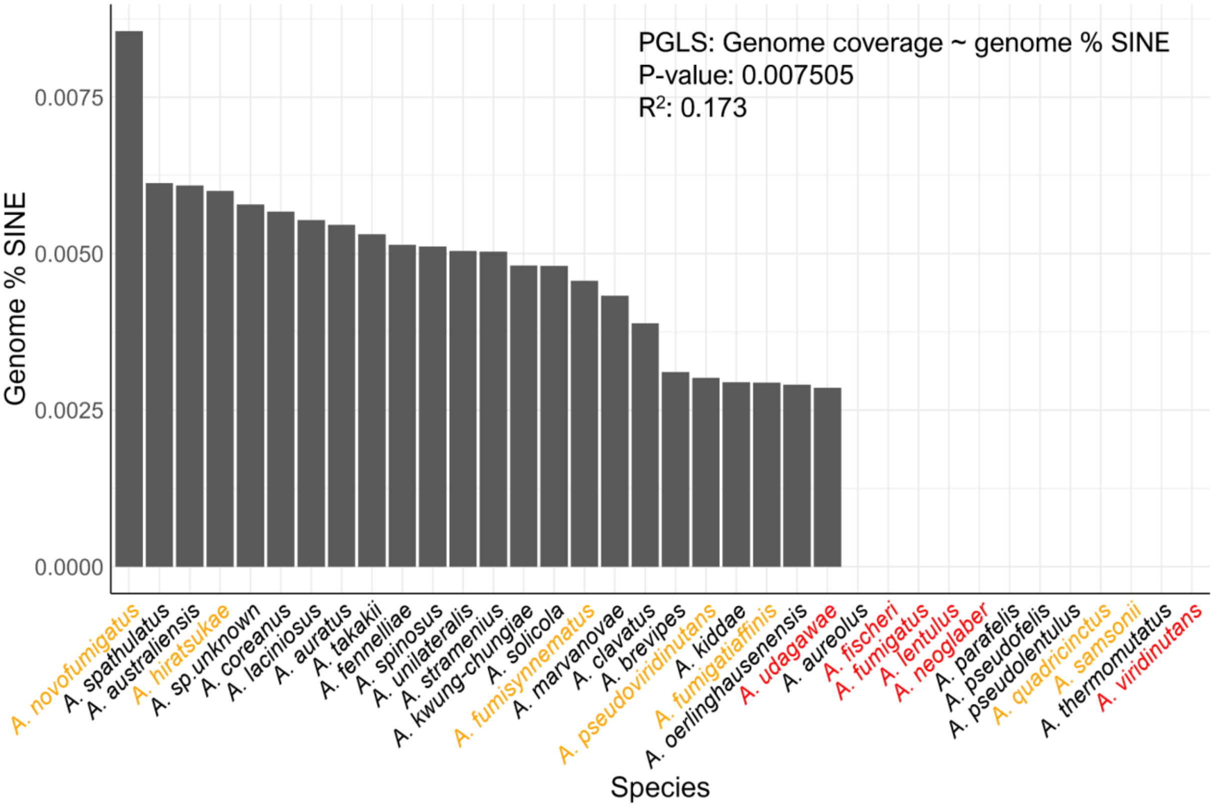


**Supplementary figure 5: Short interspersed nucleotide elements (SINEs) associate with CR.** A bar plot depicting the percentage of each species assembly accounted for by SINE content. Species are arranged by their SINE content. Species names are colored by CR. Statistics for the significant phylogenetic regression are reported in the top left.

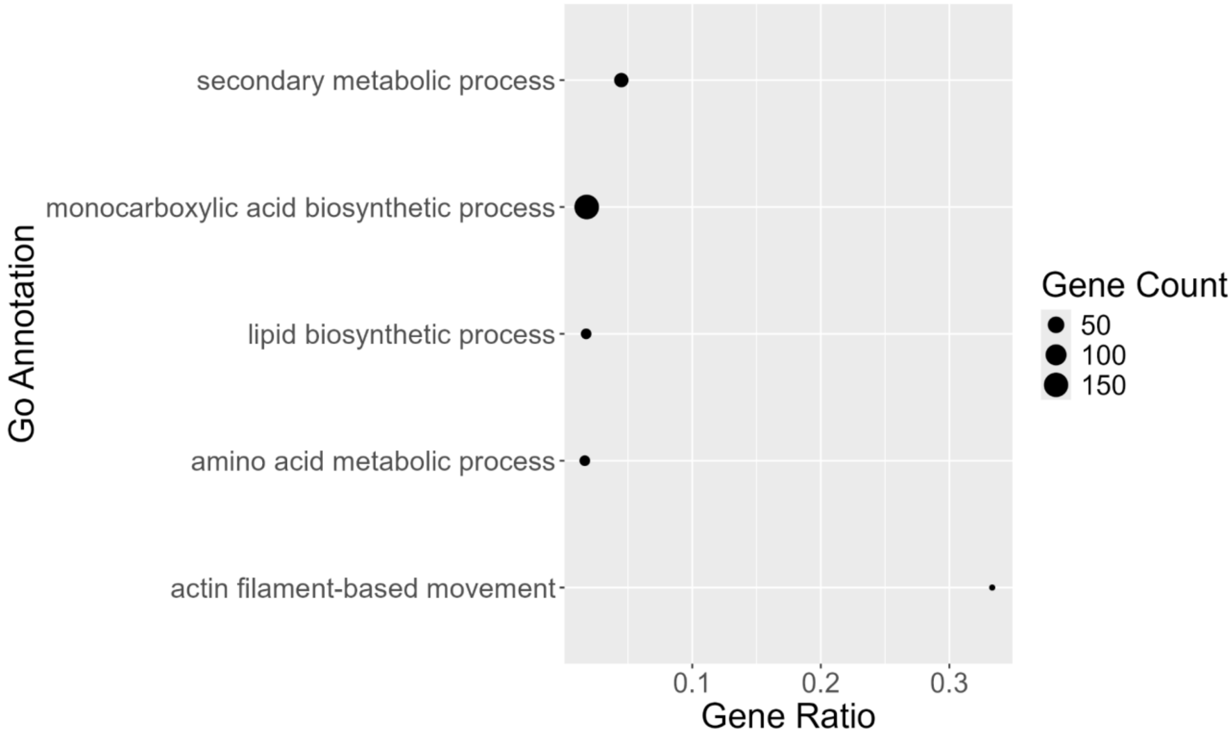


**Supplementary figure 6: Varying virulence-associated genes are enriched for secondary metabolism and membrane synthesis.** A dot plot depicting reduced enriched GO terms for the varying virulence-associated genes. All terms were significant (Fischer’s exact test, adjusted p-value $< 0.05$) before being collapsed into parent terms based on semantic similarity. Dot sizes depict how many genes are in each category. The x-axis depicts gene ratio, the number of significant genes divided by the total number of genes with the annotations.

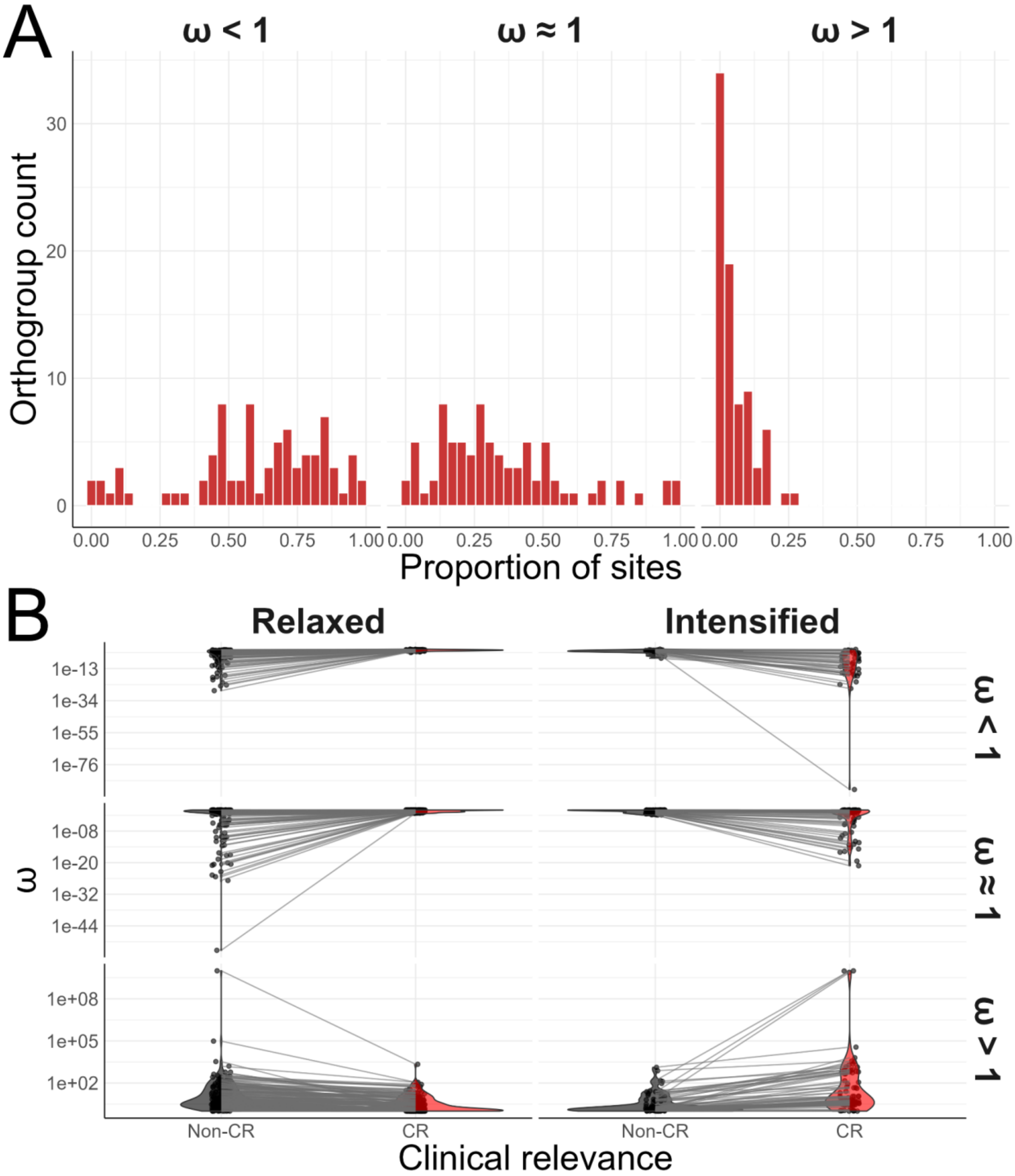


**Supplementary figure 7: Intensified negative and neutral sites have a purifying signal. (**A) Histogram depicting the proportion of sites in each gene, under intensifying selection, that are explained by the negative: dn/ds ($\omega$) $< 1$, neutral: $\omega \approx 1$, and positive: $\omega > 1$ models selection models within the Hyphy RELAX framework ($n = 81$ genes). (B) Per-gene metrics of $\omega$ under each selection model split by relaxed and intensified hits ($n = 263$ genes). Sites under relaxed selection show a positive shift for the negative and neutral models and a negative shift under the positive model; the inverse is seen in the intensified sites, showing intensified negative and neutral sites are increasingly purified and positive sites are increasingly positive relative to the non-CR species.

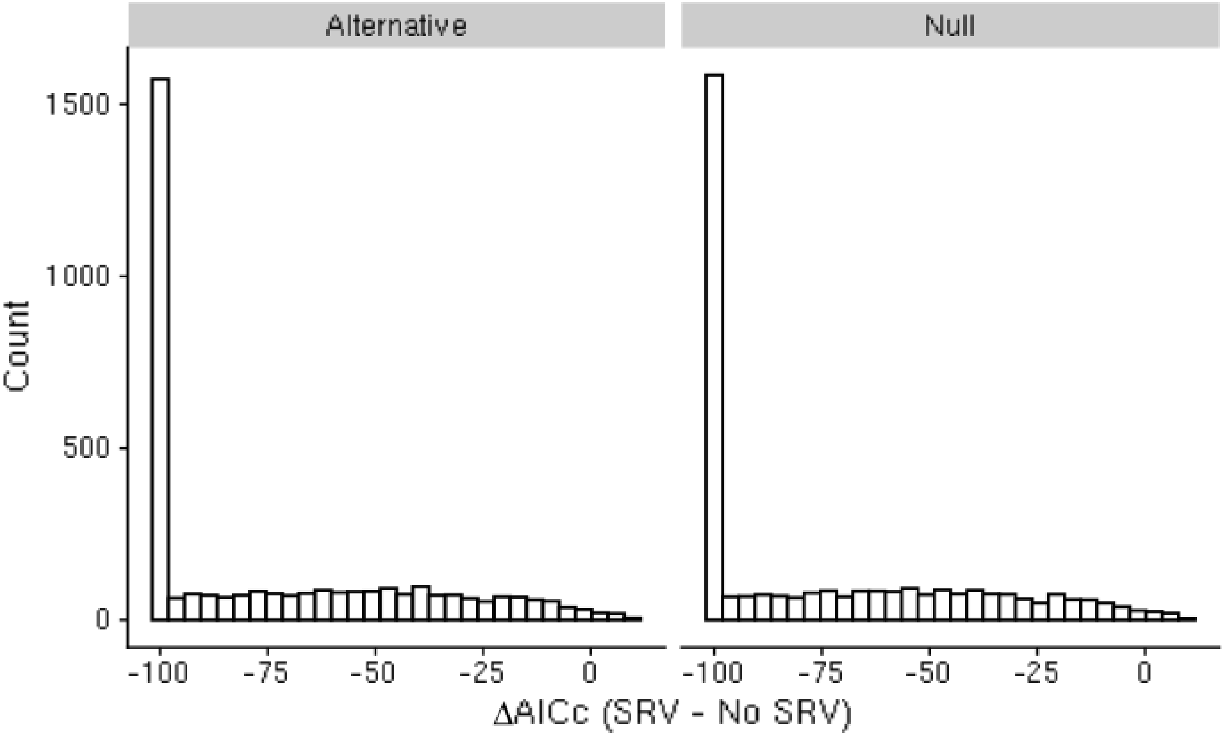


**Supplementary figure 8: Impact of including synonymous rate variation (SRV) on RELAX model fits.** Histograms depicting the distribution of $\Delta$AICc values for both the alternative and null model fits. All $\Delta$AICc values < -100 were set to -100 to ease visualization.
